# Neural control of fluid adaptation in pregnancy

**DOI:** 10.64898/2026.12.22.776207

**Authors:** Wongyo Jung, Bochuan Teng, Yuki Oka

## Abstract

Pregnancy requires profound adaptation of fluid balance accompanied by enhanced fluid intake and retention. Yet how the maternal brain and body recalibrate homeostatic set points to expand fluid volume has remained unclear. Here, we demonstrate that increased fluid intake and retention during pregnancy are mediated by specific neural circuits originating from the forebrain lamina terminalis. Using electrophysiology, brain-body circuit mapping and manipulation, we find that disrupting pregnancy associated increase in fluid intake delays delivery, whereas interrupting normal water retention and osmolality regulation increases stillbirth, revealing separable contributions of intake and retention to pregnancy outcomes. We further show that specific interoceptive thirst neurons engage hypothalamic presympathetic circuits to regulate water retention through a brain-kidney axis. Disrupting this descending pathway abolished pregnancy-induced water retention without affecting enhanced fluid intake. Together, these findings reveal integrated neural control of fluid adaptation during pregnancy and establish pregnancy as a model for understanding how the brain resets internal homeostatic set points.

## Main Text

Animals maintain homeostatic factors such as body temperature, osmolality, and blood pressure within narrow physiological ranges. These set points are not rigid constants; they can shift adaptively in response to changing internal and external demands (*1*). Such flexibility allows the organism to adapt to new energetic, reproductive, or environmental challenges while preserving overall stability.

Pregnancy represents a striking example of homeostatic set-point plasticity (*2, 3*). Body fluid balance is normally tightly regulated (*4–6*). However, in species with hemochorial placentation, including humans and rodents, gestation is accompanied by profound increased fluid intake and enhanced renal fluid retention, as reflected by reductions in plasma osmolality (*7, 8*). These adaptations expand maternal blood volume and establish maternal-fetal osmolality gradient, thereby supporting the fluid needs of developing fetus (*9–11*). Collectively, these observations suggests that the central nervous system actively recalibrates the defended osmolality range during pregnancy (*7*).

Although pregnancy-associated hormones, including relaxin and other circulating factors, have been implicated in promoting thirst and renal water retention, the neural substrates that implement this sustained set-point shift remain poorly understood (*12, 13*). The lamina terminalis (LT), a forebrain hub that integrates osmotic and hormonal signals to control thirst, salt appetite, and vasopressin secretion, is well positioned to coordinate these behavioral and autonomic responses (*14–16*), yet its role in set-point recalibration during pregnancy is unknown.

Here, we define genetically distinct LT neuronal populations and their downstream brain–body circuits that coordinate the dual components of fluid adaptation during pregnancy: increased water intake and enhanced renal water retention. Our work outlines a neural architecture in which behavioral and autonomic effectors are organized as parallel yet integrated control modules within the fluid homeostasis network. By establishing pregnancy as a model of dynamic set-point recalibration, this study provides a framework for understanding how the brain flexibly reconfigures organ physiology to support changing internal states.

## Results

### Pregnancy redefines the systemic set point of fluid balance

To characterize how the maternal brain and body reorganize fluid regulation during gestation, we monitored consumption and body parameters throughout pregnancy (**fig. S1A**). While non-pregnant virgin females maintained stable water and food intake, pregnant mice exhibited a progressive increase in daily water intake beginning in mid-gestation and continuing through late gestation (**Fig. 1A, and fig. S1A)**. Total body water proportion also increased early in pregnancy and remained elevated thereafter (**Fig. 1B, and fig. S1B**), indicating enhanced fluid retention. Correspondingly, serum osmolality exhibited striking regulation during pregnancy, consistent with observations in pregnant women (*3, 7*). We observed a significant dilution of serum osmolality by approximately 4-5%, which returned to the baseline right after delivery (**Fig. 1C).** Given that even a ∼1% osmotic change is sufficient to trigger thirst, this reduction reflects a substantial shift in fluid homeostasis. In contrast, urine osmolality remained unchanged (**fig. S1C**). Such diluted blood osmolality contributes to efficient fluid transfer to fetus with higher blood osmolality (**Fig. 1D**) (*10*). Thus, pregnancy establishes a new homeostatic set point accompanied by increased fluid consumption and retention as well as reduced serum osmolality (**Fig. 1E**).

**Figure 1.**
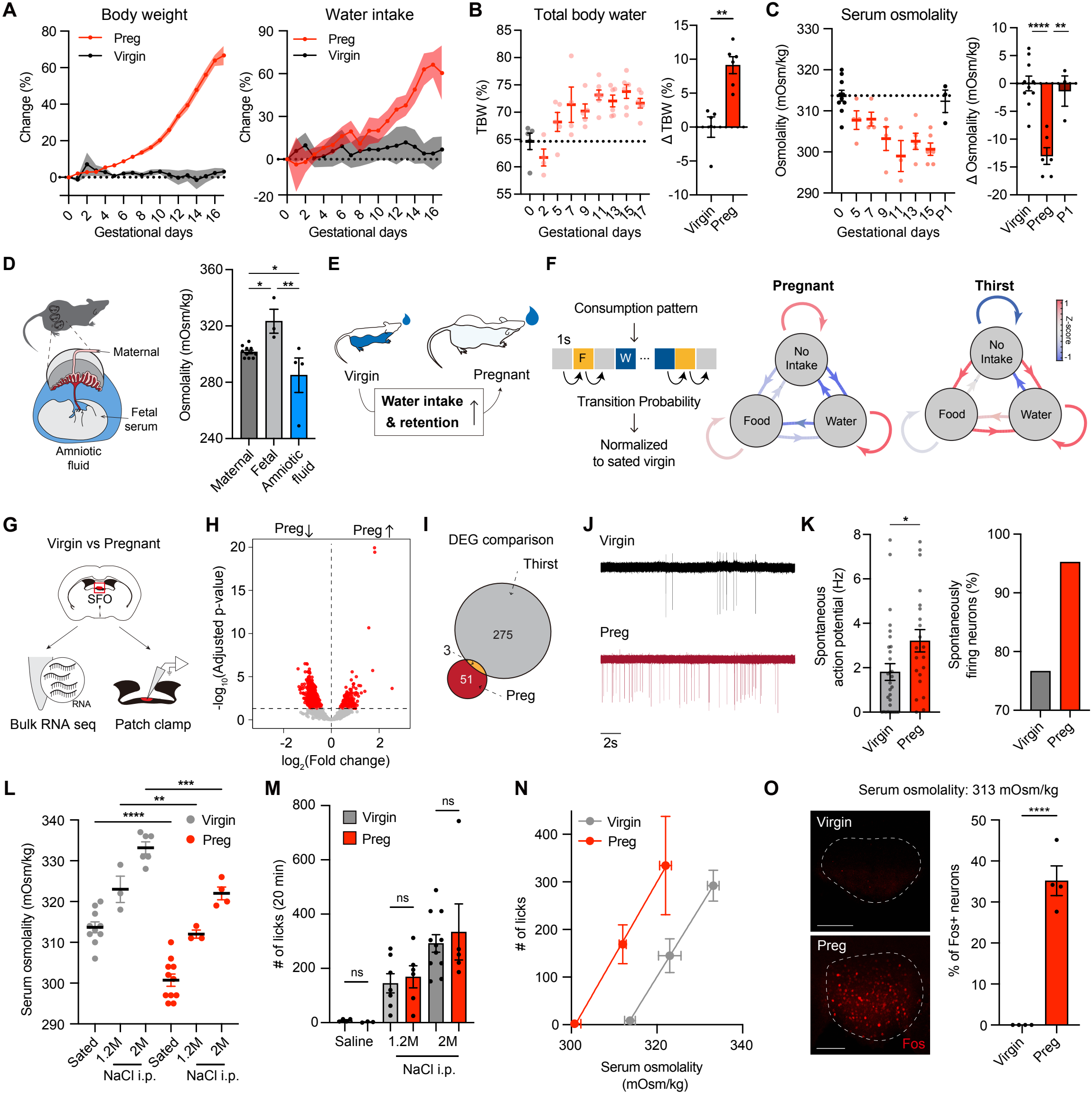
Pregnancy recalibrates set points of fluid homeostasis. (**A**) Body weight change (left) and daily water intake change (right) in pregnant and virgin groups. Day 0 is determined by plug detection (n = 9 for pregnant; n = 7 for virgin). (**B**) Total body water (TBW) normalized to body weight (left, n = 4-7). Pregnant and virgin groups on E15 are compared (right). (**C**) Serum osmolality change during pregnancy (left, n = 3-10). Data from virgin, E15, and P1 were compared (right, P1: post-partum day 1). (**D**) Maternal (E13-15), fetal (E16-E17) serum, and amniotic fluid (E17) osmolality (n = 3-11). Each dot for fetal serum represents a pooled sample from whole litters from each dam. Maternal serum data are reanalyzed from Fig. 1C for comparison. (**E**) Pregnancy enhances both water intake and retention. (**F**) Behavioral analysis of consumption patterns in pregnant and water-deprived virgin. Transition probabilities were normalized to sated virgin, with arrow color indicating changes in behavioral transitions (right, n = 4-7). (**G**) Bulk RNA sequencing and cell-attached patch-clamp recordings were performed in control and pregnant mice (E15–E17). (**H**) Volcano plot of differentially expressed genes (DEGs) in pregnant versus control SFO. Each dot represents a gene and significantly upregulated and downregulated genes are highlighted in red. (**I**) Comparison of DEGs in pregnancy and thirst. Gene expression from the SFO in water-deprived virgin and sated pregnant animals were compared to sated virgin data. Thirst DEGs were reanalyzed from publicly available dataset^17^. (**J**) Representative trace of spontaneous action potentials in virgin (black) and pregnant (red) mice. (**K**) Quantification of spontaneous activity in SFO^CaMKII^ neurons: firing frequency (left) and proportion of spontaneously firing neurons (right, n = 30 cells for virgin, n = 21 cells for pregnant group). (**L**) Serum osmolality of pregnant and virgin groups following hypertonic challenge. Animals received intraperitoneal injection of indicated hyperosmotic saline before serum measurement (n = 3-10). (**M**) Water intake over 20 minutes following hyperosmotic challenge (n = 3–11). (**N**) Relationship between serum osmolality and water intake in pregnant and virgin animals. (**O**) Representative Fos expression in the SFO of pregnant and virgin mice at matched serum osmolality (313 mOsm/kg). Pregnant mice were injected with hypertonic saline to achieve this level. Scale bar: 100µm (left). Percentage of Fos and nNos double-positive neurons among the total nNos-positive neurons in the SFO in response to 1.2M NaCl i.p. injection (right; n = 4 for Virgin, n = 4 for Preg, E12-16). Data are shown as mean ± s.e.m. *p<0.05, **p<0.01, ***p<0.001, ****p<0.0001.

Our automated behavioral analysis revealed distinct fluid consumption patterns between pregnant and thirsty animals. While thirsty animals showed increase in both drinking and transition to feeding, pregnant animals selectively increased water intake duration (**Fig. 1F**). These observations suggest that fluid intake during pregnancy differs behaviorally from canonical thirst-driven drinking. To further examine this possibility, we compared gene expression in the subfornical organ (SFO), a sensory LT nucleus that regulates drinking behavior, between late-pregnant and thirsty mice (*17*). Gene expression changes in these two states were largely non-overlapping, indicating that pregnancy engages molecular adaptations in the LT distinct from those induced by dehydration. (**Fig. 1G-I, fig. S2, and Table S1**).

How does the pregnant brain instruct animals to drink and retain more water? If the LT is involved in this adaptation, we reasoned that the activity of LT neurons should be modulated during pregnancy. To directly test this, we performed cell-attached patch-clamp recordings in SFO neurons from sated pregnant and virgin animals (**Fig. 1G**). We found that excitatory neurons in pregnant females exhibit significant higher spontaneous firing frequency compared to virgin control neurons and essentially all excitatory neurons showed spontaneous firing (**Fig. 1J, and K, and fig. S3A, and B**).

We next tested whether these functional changes are linked with behavioral adaptation. We subjected animals to graded hyperosmotic thirst and analyzed serum osmolality and drinking behavior. These hyperosmotic challenges produced a dose-dependent elevation in serum osmolality in both groups; however, the absolute osmolality values remained consistently lower in pregnant mice (**Fig. 1L).** Despite this lower baseline, pregnant females exhibited robust water drinking comparable to virgin controls (**Fig. 1M**), and osmolality-ingestion relationship shifted toward lower values during pregnancy (**Fig. 1N**). Indeed, at serum osmolality levels observed in virgin animals (313 mOsm/kg), sensory LT nuclei were strongly activated in pregnant mice, whereas sated virgins showed no Fos expression (**Fig. 1O, and fig. S3C**). Together, these findings suggest that pregnancy recalibrates central thirst thresholds.

### LT neurons mediate rapid water retention and osmolality regulation

Under dehydration, vasopressin (AVP) released from hypothalamic neurons promotes renal water retention (*18*). However, during pregnancy, serum AVP levels remain largely unchanged (*3, 19*). Furthermore, Brattleboro rats that naturally lack AVP still exhibit pregnancy-associated serum dilution (*20*), indicating the presence of AVP-independent mechanisms. Given the increased SFO neuronal activity and diluted osmolality observed in pregnant mice, we speculated that LT neurons may be involved in non-AVP fluid retention.

To test whether LT activity directly influences acute osmolality regulation, we applied optogenetic stimulation in the absence of fluid access. Surprisingly, brief photostimulation without water intake produced rapid and significant reductions in serum osmolality within 30 min (**Fig. 2A, and fig. S4A, and B**). Stimulated animals also exhibited elevated urine osmolality and reduced urine volume following stimulation (**Fig. 2B**). Similar results were obtained with chemogenetic activation (**fig. S4C**). These results suggest that increased thirst neuron activity can rapidly modulate renal water retention independent of fluid intake. Importantly, administration of desmopressin (DDAVP), an AVP analogue did not produce acute changes in serum osmolality in sated animals while it upregulated renal AQP2 expression (**Fig. 2C**) (*21*). Instead, AVP signaling increased water retention and diluted osmolality over an extended time, reflecting a slower hormonal action compared to rapid water retention regulation (**fig. S4D**).

**Figure 2.**
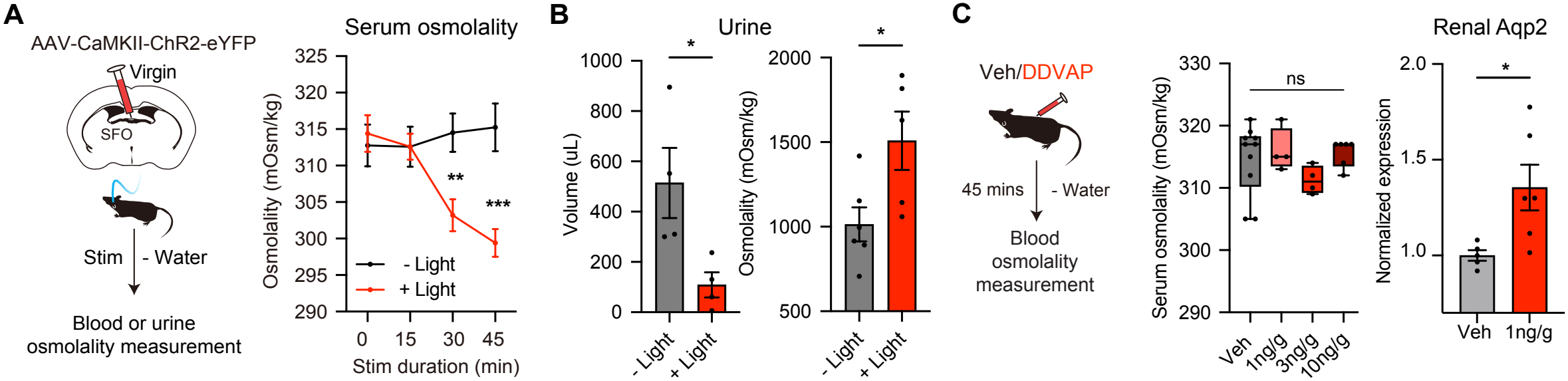
LT neurons regulate serum osmolality. (**A**) Optogenetic activation of SFO^CaMKII^ neurons without water intake (n = 4-7). Serum osmolality was measured after light stimulation. Acute osmolality drop was observed in the absence of water intake. (**B**) Urine volume (left) and osmolality (right) after optogenetic activation SFO^CaMKII^ neurons (n = 4-7). (**C**) Serum osmolality after DDAVP injection. Stimulation of AVP pathway had no acute effect on serum osmolality (left, n = 4-10). DDAVP administration (1 ng/g BW) significantly upregulated renal Aqp2 expression (n = 5 for vehicle, and n = 6 for DDAVP). Data are shown as mean ± s.e.m. *p<0.05, **p<0.01, ***p<0.001.

### Distinct LT neural populations regulate thirst and osmolality in pregnancy

The LT contains molecularly distinct populations of thirst-driving neurons expressing different hormone and peptide receptors. We have previously identified several hormone receptor–expressing populations enriched in excitatory SFO neurons, including Relaxin/insulin-like family peptide receptor 1 (Rxfp1), estrogen receptor α (ERα), and angiotensin II receptor type 1 (Agtr1a) (**fig. S5A**) (*17, 22–24*). Among these genes, Rxfp1 and ERα expression showed substantial overlap (**fig. S5B**). In contrast, the remaining SFO excitatory neurons lack Rxfp1/ ERα but express other molecules, including Agtr1a and the neuropeptide dynorphin gene Pdyn (*17*). To delineate the functional contribution of different LT populations to pregnancy-associated fluid adaptation, we focused on two largely non-overlapping classes: Rxfp1-positive (LT^Rxfp1^) and Agtr1a-positive (LT^Agtr1a^) neurons (**Fig. 3A**).

**Figure 3.**
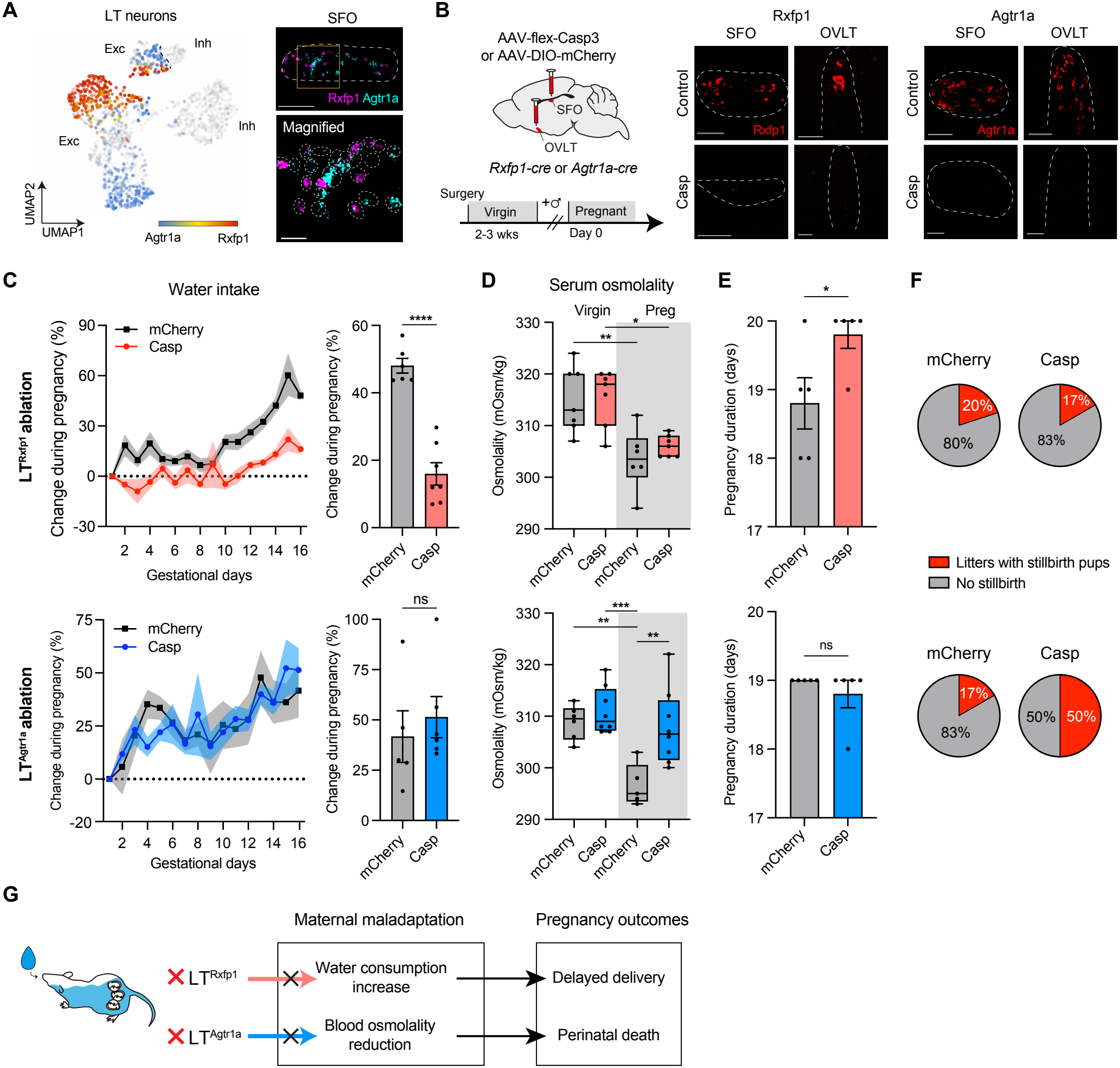
Distinct LT neurons mediate pregnancy-related adaptation in fluid intake and retention. (**A**) Rxfp1 and Agtr1 expression labels largely separable SFO neurons. UMAP embedding of LT neurons from virgin females. Rxfp1 and Agtr1a expression levels are color-coded (left). In situ hybridization of Rxfp1 or Agtr1a in SFO (top, scale bar: 100 µm). A boxed area is magnified below (scale bar: 25 µm). (**B**) Cell-type-specific ablation of Rxfp1 or Agtr1a neurons in the LT (left). Representative images of the SFO and OVLT in caspase-expressing and control animals (right, scale bars: 100 µm). More than 90% of targeted neurons are ablated. (**C**) Water intake change during pregnancy in LT^Rxfp1^ (top) or LT^Agtr1a^ (bottom) ablated and control groups (left). Data from E16 were quantified (right, n = 5-7 for each group). (**D**) Serum osmolality of LT^Rxfp1^ (top) or LT^Agtr1a^ (bottom) ablated and control groups in virgin and pregnant (E16) states (n = 5-7 for each group). (**E**) Pregnancy duration of LT^Rxfp1^ (top) or LT^Agtr1a^ (bottom) ablated and control groups (n = 5-6 for each group). (**F**) Proportion of dams delivering dead pups in LT^Rxfp1^ (top) or LT^Agtr1a^ (bottom) ablated and control groups (n = 5-7 dams for each group). (**G**) Separate contribution of LT^Rxfp1^ and LT^Agtr1a^ to fluid intake and retention adaptation during pregnancy. Data are shown as mean ± s.e.m. *p<0.05, **p<0.01, ***p<0.001.

Using individual Cre-driver lines, we ablated each class of LT neurons using Cre-dependent caspase (**Fig. 3B, and fig. S5C**). We then monitored water intake, serum osmolality, and gestational outcomes. Ablation of each neural population exhibited distinct phenotypes during pregnancy. Deletion of LT^Rxfp1^ neurons selectively impaired the pregnancy-associated increase in water intake, yet serum osmolality still declined similarly to control animals. In contrast, ablation of LT^Agtr1a^ neurons did not affect water consumption but prevented the pregnancy-associated decrease in blood osmolality **(Fig. 3C and D**). Food intake, body weight, and average pup weight were unchanged after ablation of either population (**fig. S5D-F**). In virgin females, caspase ablation had no effect on baseline water intake or osmolality regulation (**Fig. 3D, and fig. S5G**).

Ablation of these populations also produced distinct effects on pregnancy outcomes. When enhanced fluid intake was blocked in LT^Rxfp1^-ablated mice, gestational duration was significantly prolonged (∼5%), an effect not observed in LT^Agtr1a^-ablated mice (**Fig. 3E**). Conversely, failure to dilute blood osmolality was associated with a higher frequency of stillbirths (**Fig. 3F**). These results suggest that physiological and behavioral adaptations regulated by distinct LT neuronal populations influence different aspects of successful gestation (**Fig. 3G**).

### Topographically organized SFO outputs to neuroendocrine and autonomic PVN circuits

Neurons in sensory LT nuclei drives water intake primarily through projections to the median preoptic nucleus (MnPO) (*14*), whereas the downstream circuits responsible for acute water retention and osmolality regulation remain largely unknown. Because LT^Agtr1a^, but not LT^Rxfp1^ neurons are required for the pregnancy-associated osmolality regulation, we examined downstream targets that mediate signals from LT^Agtr1a^ neurons. We analyzed the SFO as a representative LT nucleus and mapped projection patterns from individual subpopulations using Cre-dependent presynaptic labeling in Agtr1a-Cre and Rxfp1-Cre mice (**Fig. 4A**). Quantitative mapping revealed that both populations project distinct but overlapping sets of hypothalamic nuclei implicated in fluid balance (**fig. S6A-D**). Among these targets, LT^Agtr1a^ neurons in pregnant animals showed particularly strong projections to the bed nucleus of the stria terminalis (BNST) and the posterior paraventricular nucleus (pPVN) compared to LT^Rxfp1^ neuron projections (**Fig. 4A**).

**Figure 4.**
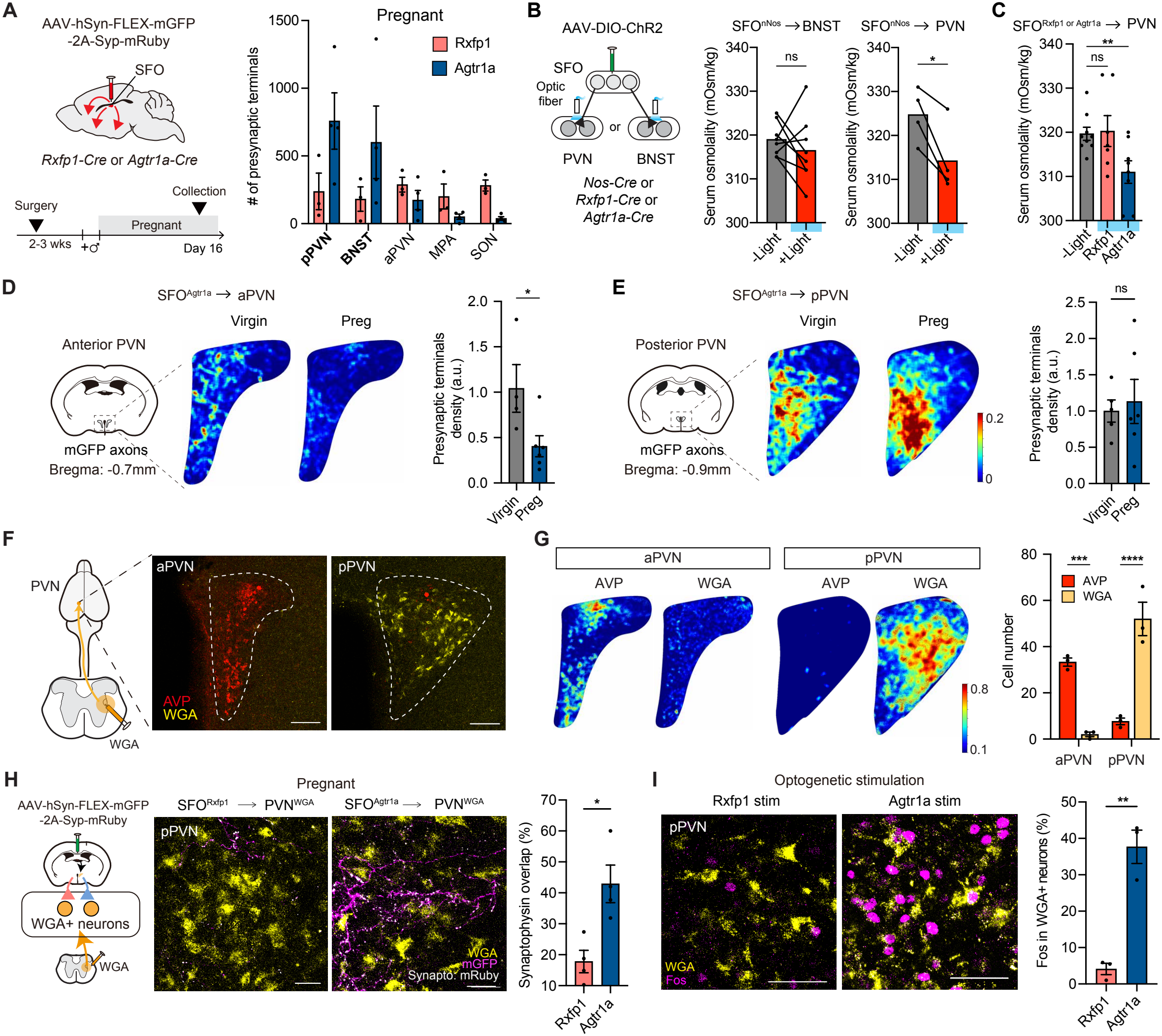
Adaptation of neural circuits for fluid homeostasis during pregnancy. (**A**) Downstream projection analysis of SFO^Rxfp1^ and SFO^Agtr1a^ neurons in pregnancy (left). Non-LT top five brain regions with the highest density are shown (right, n = 3-4). (**B**) Axonal optogenetic stimulation of SFO^nNos^ → PVN or BNST (n = 8 for BNST, n = 4 for PVN stimulation). SFO^nNos^ → PVN, but BNST projections mediated serum osmolality reduction. (**C**) Cell-type-specific axonal stimulation of SFO → PVN (n = 6-9). Stimulation of SFO^Agtr1a^ axons to the PVN recapitulated osmolality reduction. Agtr1a group without light stimulation was used as -Light control. (**D** and **E**) Topological projection patterns of SFO^Agtr1a^ neurons to the aPVN and pPVN. Average projection density was quantified across animals and normalized to the virgin groups (right, n = 4-6). (**F**) Topology of AVP neurons in the PVN and presympathetic neurons (left). Representative images of immunostaining of AVP and WGA-positive presympathetic PVN neurons in the aPVN and pPVN (right, scale bars: 100µm). (**G**) Heat maps representing AVP neurons and presympathetic neurons in the PVN (n = 3). Quantified data are shown (right). (**H**) Overlap between SFO^Rxfp1^ and SFO^Agtr1a^ neuronal axons and presympathetic PVN neurons in pregnant mice. Representative images (left) and quantified data (right) are shown (scale bars: 25 µm, n = 4). (**I**) Fos expression in presympathetic PVN neurons after optogenetic stimulation of SFO^Rxfp1^ or SFO^Agtr1a^ neurons. Representative immunohistology images (left) and quantified data are shown (scale bars: 25 µm, n = 3 for each group). Data are shown as mean ± s.e.m. *p<0.05, **p<0.01, ***p<0.001, ****p<0.0001.

To examine the functional roles of these downstream areas, we performed optogenetic terminal stimulation while monitoring acute changes in serum osmolality. Stimulation of excitatory SFO^nNOS^→BNST projections had negligible effects, whereas SFO^nNOS^→PVN projections rapidly reduced osmolality (**Fig. 4B**). These results suggest that acute fluid retention is primarily mediated through the SFO→PVN projection. We next tested the cell-type specificity using corresponding transgenic lines, and found that activation of SFO^Agtr1a^→PVN projections, but not SFO^Rxfp1^→PVN projections, selectively mediated osmolality reduction (**Fig. 4C**). Notably, SFO^Agtr1a^→PVN projections did not mediate fluid intake behavior (**fig. S7A**), an indication that this circuit selectively regulate water retention. Registration of mGFP-labeled axonal distributions onto the PVN anatomical atlas showed pregnancy-dependent spatial reorganization of these inputs. Projections from Agtr1a neurons to the anterior PVN (aPVN) were scarce in virgin animals, and further reduced during pregnancy (**Fig. 4D**). By contrast, projections to the pPVN remained dominant (**Fig. 4E**).

In the PVN, AVP neurons are localized in the aPVN, whereas presympathetic neurons are found in the pPVN (*25, 26*). Consistent with this organization, WGA tracing from the thoracic spinal cord, where sympathetic pre-ganglionic neurons reside, produced strong labeling in the pPVN (**Fig. 4F, and G**). We tested the connectivity between SFO^Agtr1a^ neurons and PVN neurons in both virgin and pregnant animals. We combined WGA retrograde tracing from the thoracic spinal cord with Cre-dependent dual-color presynaptic labeling in Agtr1a-Cre mice. These tracing studies showed extensive overlap between SFO^Agtr1a^ terminals and WGA-positive presympathetic PVN neurons, with minimal overlap with AVP neurons (**Fig. 4H, and fig. S7B, and C**). We observed greater overlap between AVP neurons with SFO^Rxfp1^ terminals (**fig. S7C**). In accordance with these anatomical results, stimulation of SFO^Agtr1a^ selectively induced Fos expression in presympathetic PVN neurons (**Fig. 4I**). Moreover, our monosynaptic rabies tracing confirmed synaptic connections from the SFO^Agtr1a^ to the spinal presympathetic neurons via the pPVN (**fig. S7D, and E**). Together, these results suggest that the SFO^Agtr1a^→pPVN→sympathetic pathway mediate acute water retention regulation independent of slow hormonal fluid retention. Similar neural connections were observed in another sensory LT nucleus, OVLT (**fig. S7E and F**).

### Sympathetic-renal pathways are essential for pregnancy-induced osmolality lowering

Previous studies have shown that pregnancy enhances renal sympathetic activity, suggesting a potential link to increased fluid retention (*27, 28*). Given anatomical connection between SFO^Agtr1a^ neurons and presympathetic PVN neurons, we hypothesized that the LT-kidney axis regulates osmolality in pregnancy via the sympathetic pathway (**Fig. 5A**). Supporting this view, chemogenetic stimulation of the pPVN→spinal pathway recapitulated blood dilution without increasing water intake (**Fig. 5B, and C**). To further characterize this pathway, we performed cell-type-specific optogenetic gain-of-function and examined the effects on the kidney. We found that SFO^Agtr1a^, but not SFO^Rxfp1^ neuron stimulation induced significant norepinephrine (NE) release in the kidney (**Fig. 5D**).

**Figure 5.**
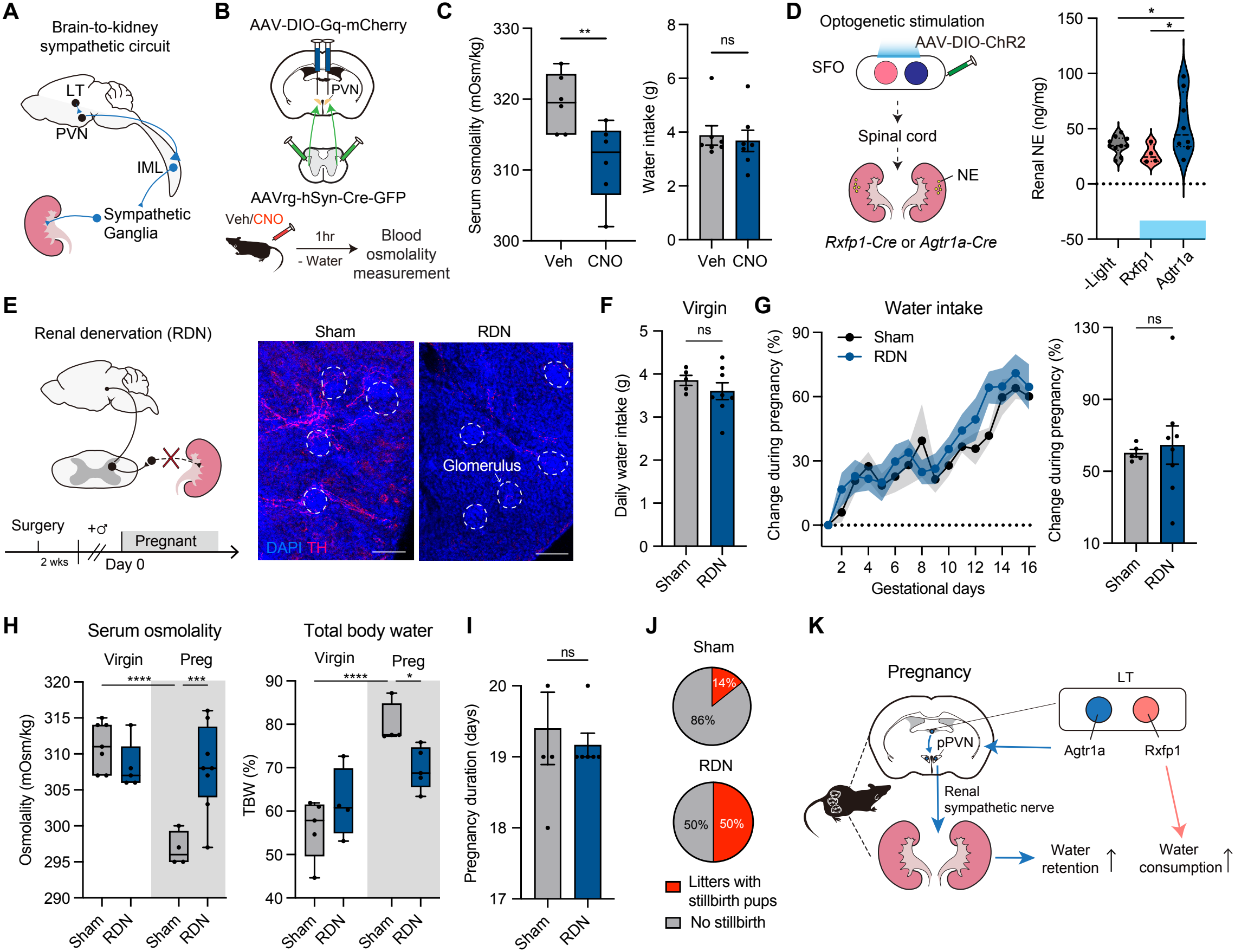
Brain-to-kidney axis for renal fluid retention. (**A**) A diagram of the brain-to-kidney sympathetic neural circuit. (**B**) Experimental paradigm of chemogenetic activation of presympathetic PVN neurons. (**C**) Serum osmolality (left) and water intake (right) following presympathetic PVN neurons activation (n = 6-7). (**D**) Acute stimulation of SFO^Rxfp1^ or SFO^Agtr1a^ neurons and renal norepinephrine (NE) levels. Kidney NE levels were quantified after a 45-min photostimulation regime (n = 4-10). Agtr1a group without light stimulation were used as -Light control. (**E**) Experimental paradigm of bilateral renal denervation (RDN, left). This surgery effectively eliminated TH-positive sympathetic innervation. Glomeruli are labeled as dotted circles (scale bar: 100µm). (**F**) Daily water intake in virgin RDN and Sham group (n = 8 for RDN, n = 5 for Sham). (**G**) Water intake change during pregnancy in RDN and Sham mice (left). Water intake change (E16) was quantified (right; n = 8 for RDN, n = 5 for Sham). (**H**) Serum osmolality (left) and TBW proportion (right) in virgin and pregnant (E16) states of RDN and Sham mice (n = 4-8 for each group). Denervation essentially abolished pregnancy-induced water retention. (**I**) Pregnancy duration of RDN and Sham group. (n = 8 for RDN, n = 5 for Sham). (**J**) Proportion of dams delivering dead pups in RDN and Sham group (n = 7). (**K**) The brain-kidney pathway reshapes fluid retention during pregnancy. Data are shown as mean ± s.e.m. *p<0.05, **p<0.01, ***p<0.001, ****p<0.0001.

To test the significance of the brain-kidney axis in pregnancy, we performed bilateral renal denervation (RDN) (*29*). This operation markedly reduced renal sympathetic innervation and NE levels (**Fig. 5E, and fig. S8A**). RDN did not affect baseline water intake in virgin animals (**Fig. 5F**), and pregnant denervated animals still exhibited normal increases in water and food intake during pregnancy comparable to control animals (**Fig. 5G, and fig. S8B, and C)**. However, these mice failed to retain water, resulting in elevated systemic osmolality (**Fig. 5H**) and reduced body water content approaching to virgin levels (**Fig. 5H**). Importantly, although RDN did not affect pregnancy duration, it increased prenatal death rate (**Fig. 5I, and J**), a phenotype observed in LT^Agtr1^-ablated animals. Similar results were obtained with chemical sympathectomy using systemic 6-hydroxydopamine (6-OHDA), which selectively ablates peripheral noradrenergic terminals (**fig. S8D-K**) (*30*). These results support our model that renal sympathetic signals originated from the LT-PVN play a central role in renal fluid retention and pregnancy fluid adaptation (**Fig. 5K**).

## Discussion

Extensive research has revealed adaptive mechanisms in peripheral organs during pregnancy (*31–33*), yet how the maternal brain–body axis undergoes adaptation has remained far less understood. Here, we demonstrate that pregnancy induces characteristic fluid homeostatic changes in mice that depend on distinct LT excitatory neural subpopulations. Specifically, Rxfp1-expressing neurons are required for the pregnancy-driven increase in water consumption, whereas Agtr1a-expressing neurons mediate enhanced water retention. Notably, we found that Agtr1a neurons in the SFO project preferentially to presympathetic PVN neurons, and that renal sympathetic input is essential for pregnancy-induced water retention.

Maladaptation of fluid homeostasis during pregnancy has serious clinical consequences, including preeclampsia and pregnancy-induced hypertension, and can compromise fetal survival (*34–37*). A hallmark of hemochorial placentation is a reduction in plasma osmolality, which is thought to facilitate blood volume expansion and maintain optimal osmotic gradients for placental nutrient exchange (*38, 39*). In our study, cell-type-specific ablation and renal denervation disrupted this osmotic adaptation, preventing the normal decrease in osmolality and leading to increased stillbirth rates. In contrast, failure to augment water intake resulted in delayed parturition. Together, these findings demonstrate that distinct components of fluid regulation independently contribute to specific pregnancy complications.

The LT expresses a diverse set of pregnancy-related hormone receptors, consistent with a role as an integrative hub for endocrine signals. Rxfp1, ERα, and Agtr1a are enriched in excitatory neurons, whereas progesterone and prolactin receptors are present in both excitatory and inhibitory populations, and oxytocin receptors are expressed in LT-specific astrocytes (**fig. S9A, and B**). Our results show that intracerebroventricular relaxin robustly induces drinking and activates LT neurons, but does not recapitulate the pregnancy-associated reduction in osmolality, suggesting that coordinated hormonal and circuit-level mechanisms are required (**fig. S9C, and D**). Defining how individual receptor pathways shape LT function will be important for resolving the molecular basis of maternal fluid regulation.

We further identify the sympathetic nervous system as a key effector of maternal water retention. Pregnancy elevates renal sympathetic activity, and we show that this input through the LT-PVN pathway is required for osmotic reduction. In parallel, the kidney undergoes substantial remodeling, including increased medullary volume and elevated aquaporin-2 expression (*40, 41*). Given that sympathetic innervation is concentrated in the renal cortex, neural and intrinsic renal mechanisms are likely to act in concert to regulate water handling (*42*). Elucidating how these molecular pathways in the kidney interact will be essential for a complete understanding of maternal fluid homeostasis.

Together, these findings establish pregnancy as a model for how the brain resets physiological setpoints through coordinated, cell-type-specific brain–body interactions. Beyond fluid balance, multiple homeostatic variables such as temperature, acid–base status, and glucose metabolism are similarly reprogrammed during pregnancy (*43–45*). This framework provides a basis for understanding how neural circuits dynamically adjust internal setpoints across physiological states.

## Acknowledgments

We thank the members of the Oka laboratory for helpful discussion and comments; M. Oka and A. Tufenkjian for maintaining and genotyping mouse lines; S. Liu for help on bulk mRNA sequencing; U. Choi for advice on kidney immunohistochemistry; Office of Laboratory Animal Resources (OLAR) for animal care.

## Author contributions

Conceptualization: YO, and WJ. Methodology: WJ. and BT. Investigation: WJ. and BT. Analysis: WJ. Visualization: YO. and WJ. Funding acquisition: YO. Supervision: YO. Writing – original draft: YO. and WJ. Writing – review & editing: YO.

## Data, code, and materials availability

Additional data and code that support the finding of this study are available from the corresponding author upon reasonable request. There is no newly created material in this paper.

## Materials and Methods

### Mice

All experimental procedures followed the US National Institute of Health guidelines for the care and use of laboratory animals, and were approved by the California Institute of Technology Institutional Animal Care and Use Committee (IACUC; protocol numbers 1694, 1866, and 1883). Mice at least 8 weeks old were used for all behavior experiments and data collections. All animals used for experiments were females, unless otherwise noted. C57BL/6J (#000664) and Agtr1a-Cre (#030553) were purchased from The Jackson Laboratory. The Rxfp1-Cre line was generated in our previous publication^17^. All mice were housed in a temperature- and humidity-controlled environment with a 13 hr:11hr light:dark cycle with ad libitum access to chow and water unless otherwise noted.

### Viral constructs

The following viruses were purchased from UNC Vector Core: AAV2-EF1a-DIO-hChR2-eYFP (5.6 × 10^12^ genome copies per ml), AAV2-EF1a-DIO-mCherry (5.7 × 10¹² genome copies per ml), AAV5-CaMKIIa-hM3D(Gq)-mCherry (1.7 × 10¹² genome copies per ml), AAV5-Flex-taCasp3-TEVp (4.5 × 10¹² viral genome copies per ml), AAV1-CA-FLEX-RG, (4 × 10^12^ copies per ml), AAV1-EF1a-FLEX-TVA-mCherry (6 × 10^12^ copies per ml). The following viruses were purchased from Addgene: AAV5-CamKIIa-hM4D(Gi)-mCherry (3 × 10^12^ copies per ml), AAV5-CaMKIIa-hChR2(H134R)-mCherry (1 × 10¹³ genome copies per ml), AAV1-hSyn-FLEX-mGFP-2A-Synaptophysin-mRuby (7 × 10¹^2^ genome copies per ml), AAVrg.hSyn.HI.eGFP-Cre.WPRE.SV40 (7 × 10^12^ genome copies per ml), AAV2-hSyn-DIO-hM3D(Gq)-mCherry (6 × 10¹² viral genome copies per ml). The following viruses were purchased from Salk Institute: EnvA G-deleted Rabies-mCherry (1.6 × 10^8^ transduction units per ml).

### Pregnancy

All pregnancies were induced by natural timed-mating. Every morning, vaginal plugs were checked to detect pregnancy. Confirmation of a vaginal plug was defined as Day 0 of pregnancy (E0). Delivery of pups was also checked every morning, and the weight and number of pups were recorded on the day of delivery, including both alive and stillbirth. Animals with uncertain parturition were excluded from analysis. All animals used for experiments were nulliparous.

#### Surgery

##### Stereotaxic surgery

Surgical procedures were performed as previously described^14^. Briefly, ketamine (100 mg/kg body weight) and xylazine (5 mg/kg body weight) were injected intraperitoneally for anesthesia, and ketoprofen (5 mg/kg) was injected subcutaneously. Mice were placed on a stereotaxic apparatus (Narishige, SR-5M-HT) and on a heating pad at 37 °C. The virus in the micro-glass pipette was delivered by a microprocessor-controlled injection system (World Precision Instruments, Nanoliter 2000) at 50–100 nl/min. We used the following coordinates for virus injection into each brain region: SFO (AP 4030, ML 0, DV 2550) and OVLT (AP 2700, ML 0, DV 4900). For optogenetic and chemogenetic experiments, 100–120 nl (for SFO) of virus was delivered. For optogenetic experiments, 200 μm optic fiber implants were placed 200 µm above the virus injection site. For axon terminal stimulation, following coordinates were used for optic fiber implants: PVN (AP 4080, ML 205, DV 4500), BNST (AP 3000, ML 1000, DV 4300). The implant was made by attaching a fiber bundle (Thorlabs, FT200EMT) to a ceramic ferrule (Thorlabs, CF230-10) with epoxy. For ablation experiments, 200 nl (SFO) and 100 nl (OVLT) of virus were delivered in the same surgery. For synaptic tracing experiments, 100 nl of virus were delivered at SFO, and 60-70 nl of virus were delivered at OVLT. For ICV infusion, the canula was implanted at lateral ventricle (AP 4030, ML 1250, DV 2100). All animals were allowed to recover and waited for virus expression for at least two weeks. After experiments, animals were euthanized for histological examination.

##### Renal denervation

The procedure for renal denervation was adapted from Wang et al^29^. To summarize, the mice were anesthetized with ketamine (100 mg/kg body weight) and xylazine (5 mg/kg body weight) through i.p. injection, and buprenorphine XR (3.25 mg/kg body weight) was injected subcutaneously before surgery. Then mice were placed on a heating pad, the abdomen was incised along the midline, and the left kidney with renal nerve was exposed. Using ultra-fine tip tweezers, the renal nerve was surgically removed. Then, 10% phenol/ethanol solution was applied onto the renal artery by wrapping the artery with weighing paper containing the phenol solution. The same procedure was repeated on the opposite side of the kidney. Animals underwent at least 10 days of recovery before experiments. Successful renal denervation was confirmed by norepinephrine enzyme-linked immunosorbent assay. RDN or sham animals were sacrificed 2-3 days after delivery, and both kidneys were collected for ELISA.

##### Retrograde tracing for spinal-projecting PVN neurons

For retrograde tracing from the spinal cord, mice were anesthetized as described above. A midline incision along the back was made, and the surrounding muscles were separated. Minimal laminectomy was performed at T10–T12. After exposing the spinal cord, a micro-glass pipette was inserted using a stereotaxic apparatus at specific coordinates (470 µm lateral from the midline, and 450, 550 µm from the dorsal surface). WGA (100 nl, WGA 647, 5 mg/ml; W11261, Thermo Fisher) at each depth was delivered using a microprocessor (100 nl/min). To check unexpected leakage, injections were made unilaterally, and unilateral labeling of WGA in the PVN was confirmed.

For mono-synaptic retrograde tracing, AAVrg-hSyn-Cre-eGFP was injected into the T10-T12 of spinal cord, then 150 nl of AAV-CA-FLEX-RG and AAV-EF1a-FLEX-TVA-mCherry (mixed in 4:1 ratio) was injected into PVN. After 14-18 days later, EnvA-ΔG-mCherry was injected into the PVN, and animals were collected after 9 days. For chemogenetic activation of spinal cord projecting PVN neurons, AAVrg-hSyn-Cre-eGFP was injected into same area of spinal cord, and AAV-DIO-Gq-mCherry was injected into PVN bilaterally.

##### Behavior assays

For daily intake measurement, all animals were single-housed. Changes in water and food mass were measured every day at the same time. Percentage change was calculated (daily measurement – baseline value) / baseline value × 100.

For measuring the water-drinking response, 1.2 M NaCl solution (5 ml/kg body weight) was injected into virgin and pregnant mice, which were then placed into the behavior chamber without food and water. After 10 minutes, water access was allowed, and total water licking was measured for 20 minutes using a custom gustometer (Dialog Instruments). These animals were neither trained nor exposed to NaCl injection beforehand.

For Fos response measurement in the LT after NaCl injection, both pregnant and non-pregnant females received i.p. injection of 1.2 M NaCl (5 ml/kg body weight), were placed into new cages without food and water, and were collected after 1 hour.

##### Automated behavior analysis of transition probability in consumption patterns

Second-scale consumption pattern data, measured by the BioDAQ system (Research Diets), were categorized into no-consumption (N), water (W), or food (F) consumption. Both pregnant and sated virgin groups were habituated to the BioDAQ system before data recording. The 24-hour water-deprived group (24 hour WD) was deprived of water access for 24 hours prior to data recording. Transitions between different categories were counted in the sated pregnant (Preg), sated virgin, and 24 hour WD groups. Transition probabilities were calculated as the proportion of transitions from a given state to another state (e.g., W → F transitions divided by all transitions originating from W). Transition probability from the Preg and 24 hour WD groups (e.g., W → F) were then z-score normalized by the average corresponding value of the sated virgin group (e.g., W → F). Due to the rapid quenching of thirst, we analyzed the first 4 hours after water port opening. The food was always accessible during experiments.

##### Chemogenetic activation

For chemogenetic activation of SFO^CaMKII^ neurons, wild-type virgin females expressing hM3Dq in SFO^CaMKII^ neurons were injected with CNO (1 mg/kg; Tocris, 4936) or PBS through i.p. injection (10 ml/kg) in their home cages. For the CNO groups, water was either freely available (CNO-ad lib) or limited to 4 grams (CNO-WR) (the average daily water intake of control mice). Twenty-four hours after injection, water consumption of the CNO-ad lib and control groups was measured. Then, blood from each mouse was collected from the submandibular vein to measure blood osmolality.

##### Optogenetic activation

For ChR2 stimulation experiments, a 473 nm light pulse sequence was delivered through an optical cable (Doric Lenses, MFP-FC-ZF) using laser pulse generators (Quantum Composers, Sapphire 9200). The laser intensity was adjusted to 5 mW at the tip of the optic fiber. Light stimulation was then applied with a pulse width of 20 ms and a frequency of 20 Hz, following a 1-second on and 3-seconds off protocol. After 15-45 minutes of stimulation, the blood was collected and the serum osmolality was measured. Same stimulation regime was used for renal NE measurement under SFO stimulation.

For checking Fos expression in WGA PVN neurons after optogenetic stimulation, 20 ms pulse width, 20 Hz, and a 1-second on/3-seconds off laser stimulation protocol were applied to the SFO. After 1 hour and 20 minutes from the start of laser stimulation, animals were sacrificed, and the brains were collected for immunohistochemistry.

##### ICV infusion

For ICV infusion of relaxin (mouse relaxin, 100 ng/µl, R&D systems, 6637-RN), solution was preloaded into the Microliter Syringe (Hamilton, 80370). Animals were habituated in the experiment chamber 5 minutes. A total of 3 µl of solution was infused over one minute. Animals exhibited rapid water drinking response in 5 minutes after infusion. For blood osmolality measurement, the same concentration and volume of relaxin were infused and blood was collected after 45 minutes later. Successful implantation was confirmed by infusion of Evans Blue (Santa Cruz, CAS 314-13-6) followed by histology of the brain.

#### Bulk RNA sequencing

##### Sample preparation

Mice were anesthetized with isoflurane, and the brains were rapidly extracted. The extracted brains were immediately dropped into ice-cold PBS. Brain sections (2 mm) containing the SFO were cut using a razor blade on a stainless-steel brain matrix (51392, Stoelting) and transferred to a dissection dish on ice-cold PBS. Microdissection of the SFO was performed as previously described^17^. The dissected SFO was dissolved in Trizol and homogenized. After chloroform addition and 2–3 minutes of incubation at room temperature, the solutions were centrifuged at 12,000 g for 15 minutes at 4 °C. The aqueous phase was transferred into a new tube, and RNA was extracted following the manufacturer’s instructions (QIAGEN, RNeasy Plus Mini Kit).

RNA quality and integrity were assessed using an Agilent 2100 Bioanalyzer. Ribosomal RNA was then depleted following the manufacturer’s instructions (New England Biolabs, NEBNext® rRNA Depletion Kit v2).

##### Library preparation and sequencing

RNA-seq libraries were prepared using the NEBNext® Ultra™ II RNA Library Prep Kit for Illumina® (NEB #E7770S/L, #E7775S/L) and NEBNext Multiplex Oligos for Illumina® (Unique Dual Index UMI Adaptors; NEB #E7416), following the manufacturer’s instructions. Libraries were quantified and sequenced on an Illumina MiSeq platform.

##### Preprocessing and Alignment

Raw sequencing reads were first assessed with FastQC for quality checks. The reads were then aligned to the mouse reference genome using HISAT2, and gene-level counts were obtained with the *featureCounts* package^46,47^.

##### Analysis

Count data were analyzed using the DESeq2 R package^48^. Genes with raw counts lower than 50 were excluded from all samples. Differentially expressed genes were determined by an adjusted p-value less than 0.05 and a log2(fold change) greater than 1. Volcano plots were generated to visualize DEGs. Gene Ontology (GO) analysis was performed using the *enrichR* package and *GO_Biological_Process_2021* library. For DEG comparison between thirst and pregnancy condition, single-cell RNA sequencing data from previous publication (GSE154048) were analyzed to determine the thirst-induced DEGs in SFO. Briefly, genes expressed in at least 5% for sated and thirst conditions were filtered for analysis, then DEGs were defined as adjusted p-value less than 0.05 and a log2(fold change) greater than 1. Overlap between the thirst-induced and pregnancy-induced DEGs was quantified.

##### Single-cell RNA Sequencing Analysis

Single-cell RNA seq data from GSE154048 was used to compare pregnancy-hormone receptor expression in LT. LT cells from females were filtered based on the Xist (X-inactivation marker) expression, then the cells with detected genes < 1,000, or >45,000 were retained for quality control. Genes expressed fewer than 10 cells were excluded. Counts were normalized to total 10,000 molecules per cell, log-transformed and scaled.

Rxfp1, Agtr1a, and Esr1 expression from count matrices in female water-sated conditions was plotted into UMAP embedding. For combinatorial expression plot (Fig. 3A), relative expression score (*Rxfp1 expression* – *Agtr1a expression*) / (*Rxfp1 expression* + *Agtr1a expression*) was mapped onto blue-to-red colormap representing Agtr1a- to Rxfp1-dominant expression.

##### Bioelectric Impedance Analysis

Mice were anesthetized with isoflurane, and four 30-gauge needles were inserted subcutaneously and connected to the BIA device (InBody M20, InBody, South Korea). Ten repeated measurements of impedance at multiple frequencies (5 kHz, 50 kHz, and 250 kHz) were performed with the BIA device, and the averaged value for each impedance was used for analysis. The distance between the ground pins was measured each time. The square of the distance divided by the measured impedance (L²/Z) was then used to estimate the mass of water content. For total water content estimation, we first assessed the correlation between L²/Z₂₅₀ₖ_Hz_ and the actual mass of total body water. To do this, animals were euthanized immediately after the BIA measurement, body weight was recorded, and they were desiccated for at least 48 hours. The weight difference before and after desiccation was used as the ground truth for total body water. Linear regression was used to correlate actual total body water and L²/Z₂₅₀ₖ_Hz_ (R² = 0.9576, TBW (g) = 0.003358 × (L²/Z₂₅₀ₖ_Hz_) – 0.002961). All mice used were females, including five sated non-pregnant mice, six 24-hour water-deprived mice, and six sated pregnant mice (day 15–17). This formula was used for estimating the TBW of other animals.

##### Body fluid osmolality measurement

For blood collection, the submandibular vein was minimally punctured using a sterile lancet. Collected blood was stored at RT for 40 min, then centrifuged at 4 °C, 1600 g for 20 min.

For urine collection, mice were introduced into a metabolic cage (TECHNIPLAST) for two hours, and urine was collected. For optogenetic experiments with urine collection, the SFO was stimulated for first 45 minutes using 1s-on and 3s-off regime (20Hz, 5mW, 20ms width) during 2 hours of urine collection. All collections were performed in the light cycle.

For measuring changes in blood osmolality after NaCl solution injection, sated non-pregnant and pregnant mice were injected with 1.2 M or 2 M NaCl solutions (5 ml/kg body weight). The mice were then placed into a new cage without food or water. After 10 minutes, blood was collected and serum osmolality was measured.

All osmolality measurements was made using a Vapro osmometer following the manufacturer’s instructions.

##### Electrophysiological recordings

Coronal brain slices (200 – 250 μm) were obtained using a vibratome (VT-1000s, Leica) in ice-cold NMDG-ACSF^49^ (92 mM NMDG-Cl, 2.5 mM KCl, 1.25 mM NaH_2_PO_4_, 30 mM NaHCO_3_, 25 mM Glucose, 20 mM HEPES, 10 mM, MgSO_4_, 0.5 mM CaCl_2_, 2mM Thiourea, 5 mM Na-ascorbate, 3 mM Na-pyruvate, pH 7.3 – 7.4 and bubbled with 95% O_2_/5% CO_2_). The slices were recovered at 34.5 °C in NMDG-ACSF for 12 minutes then incubated in HEPES-holding ACSF (92 mM NaCl, 2.5 mM KCl, 1.25 mM NaH_2_PO_4_, 30 mM NaHCO_3_, 25 mM Glucose, 20 mM HEPES, 2 mM, MgSO_4_, 2 mM CaCl_2_, 2mM Thiourea, 5 mM Na-ascorbate, 3 mM Na-pyruvate, pH 7.3 – 7.4 and bubbled with 95% O_2_/5% CO_2_) at room temperature until use.

For cell-attached recordings, slices were placed in a recording chamber perfused with ACSF^49^ (124 mM NaCl, 2.5 mM KCl, 1.25 mM NaH_2_PO_4_, 24 mM NaHCO_3_, 12.5 mM Glucose, 5 mM HEPES, 1 mM MgSO_4_, 2 mM CaCl_2_, pH 7.3 – 7.4 and bubbled with 95% O_2_/5% CO_2_) on an upright microscope (Examiner.D1, Zeiss). Thin-wall borosilicate pipettes (OD 1.5 mm, ID 1.17 mm; Sutter Instrument) were pulled on a P-97 micropipette puller (Sutter Instrument) and fire-polished to a tip resistance of 2–3 MΩ. The recording pipettes were filled with ACSF. Signals were amplified with a MultiClamp 700B, low-pass filtered at 3 kHz, and digitized at 20 kHz (Digidata 1550A; Molecular Devices). Action potentials were determined using find_peaks function in Python scipy package.

##### Total sympathectomy

For ablation of the whole-body sympathetic nervous system, freshly prepared 200 µl of 6-OHDA (10 mg/ml dissolved in 2% ascorbic acid) was injected subcutaneously^30^. Control mice received the same amount of 2% ascorbic acid solution injection. After experiments, all animals were euthanized and kidneys were collected for norepinephrine (NE) ELISA. Successful ablation of the sympathetic nerves was confirmed by NE ELISA after delivery.

##### RNAscope-based multi color in situ hybridization

In situ hybridization was performed as previously described with the RNAscope™ Multiplex Fluorescent Reagent Kit v2 (Advanced Cell Diagnostics, #323100). Freshly frozen brains were collected and cryo-sectioned at 10 µm. They were mounted on Superfrost Plus slides (22-037-246, Fisher Scientific) and pretreated and processed for the RNAscope assay following the manufacturer’s instructions. Following probes were used: mCherry (513201-C2), Agtr1a (481161-C3), Rxfp1 (458001). The sections were imaged by confocal microscopy using ×20 z-stacks.

##### Immunohistochemistry

Mice were euthanized, and cardiac perfusion was performed with PBS and 4% paraformaldehyde (PFA). For brain immunohistochemistry, the brain was collected and further fixed in PFA solution overnight at 4 °C. The brain was then coronally sectioned at 100 µm using a vibratome (VT-1000 S, Leica). The brain slices were blocked (10% donkey serum, 0.2% Triton X-100 in PBS) for 30 min at RT, and primary antibodies (1:500; rabbit anti-FOS, Cell Signaling, #2250; goat anti-nNOS, Biotechne, AF2416; Guinea pig anti-AVP, BMA BIOMEDICALS, T-5048) were applied at 4 °C overnight. After three PBS washes, secondary antibodies (1:500; Jackson ImmunoResearch) were applied with DAPI (2 µg/ml) for 4–6 hours at RT.

For kidney immunohistochemistry, collected kidneys were post-fixed for 2 hours at 4 °C in 4% PFA, then sectioned at 100 µm using a vibratome. Kidney slices were incubated in blocking buffer for 45 minutes and stained with primary antibody (1:500; chicken anti-TH, Abcam, ab76442) overnight at 4 °C. After three washes with blocking buffer, kidney slices were incubated with the secondary antibody for 1.5 hours at RT.

##### Measurement of NE kidney concentration

Both kidneys were harvested during the light phase and transferred into separate, freshly prepared solution (0.01 N HCl, 1 mM EDTA, 4 mM sodium metabisulfite).The kidneys were completely homogenized and centrifuged at 12,000 g for 10 minutes at 4 °C. The aqueous phase was collected and processed for the ELISA assay following the manufacturer’s instructions (Norepinephrine ELISA Kit, Abnova, #KA3836). Averaged NE concentration from both kidneys was used for analysis.

##### Connectivity analysis

For quantification of connectivity, we measured the mGFP intensity and presynaptic terminals labeled by mRuby. Background-corrected intensity of mGFP in each brain region was measured using NIH ImageJ software. Presynaptic terminals were also quantified using ImageJ’s Analyze particles function. For comparison of synaptic connectivity changes of SFO^Agtr1a^ neurons during pregnancy, quantified presynaptic terminals were normalized to the measured intensity of mGFP at the injection site (SFO).

For quantification of projections onto AVP or WGA neurons, presynaptic terminals inside the WGA or AVP neurons’ boundary were detected using ImageJ’s Analyze particle function.

##### Registration of PVN images into brain atlas

PVN regions in each image were segmented based on the DAPI image. The binary mask of each image was used to register it to the binary mask of the anterior and posterior PVN from the brain atlas, separately. For training, an STN model, adopted from Jaderberg et al.^50^, was implemented in PyTorch to learn affine 2D transformations. The STN model was trained to minimize the MSE error with the Adam optimizer for 8,000 epochs. For alignment, the images were fed into the trained STN model. An averaged heatmap was plotted from each group of images.

## Supplementary Figures Legends

**Figure S1.**
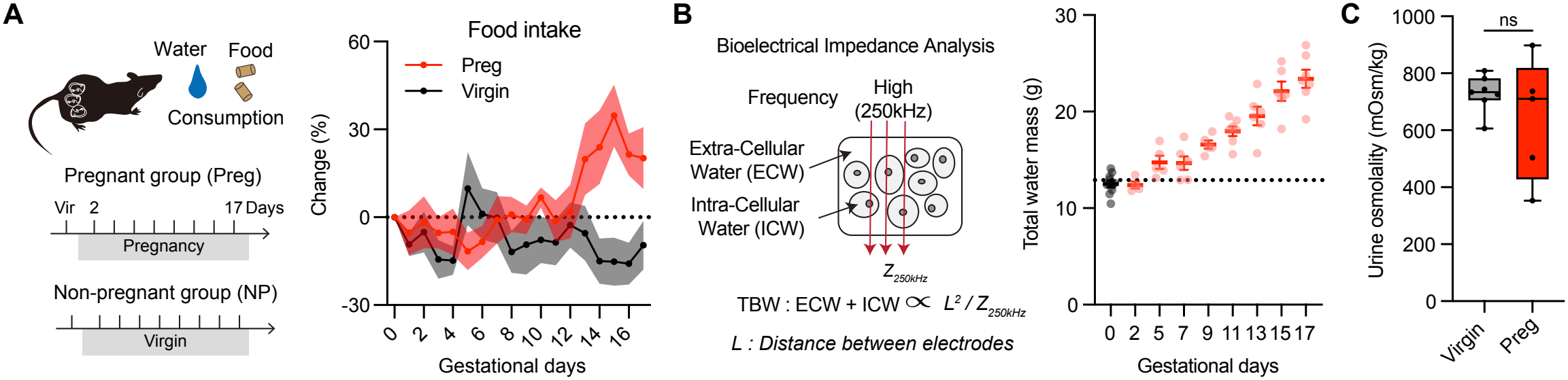
Maternal homeostasis adaptation in pregnancy. (**A**) Daily consumption is monitored from virgin to near-term pregnancy (left). Changes in food intake in pregnant and virgin groups (n = 9 for pregnant, n = 6 for virgin). (**B**) BIA analysis was used to estimate total body water (TBW). Impedance (Z_250kHz_) was divided by the length between electrodes (*L*) and used to estimate body water mass. ICW : intra-cellular water, ECW: extra-cellular water, TBW : total body water. Total body water mass across different stages of gestation is shown (right, n = 4-10). (**C**) Urine osmolality comparison in pregnant (E12-16) and virgin groups. Data are shown as mean ± s.e.m.

**Figure S2.**
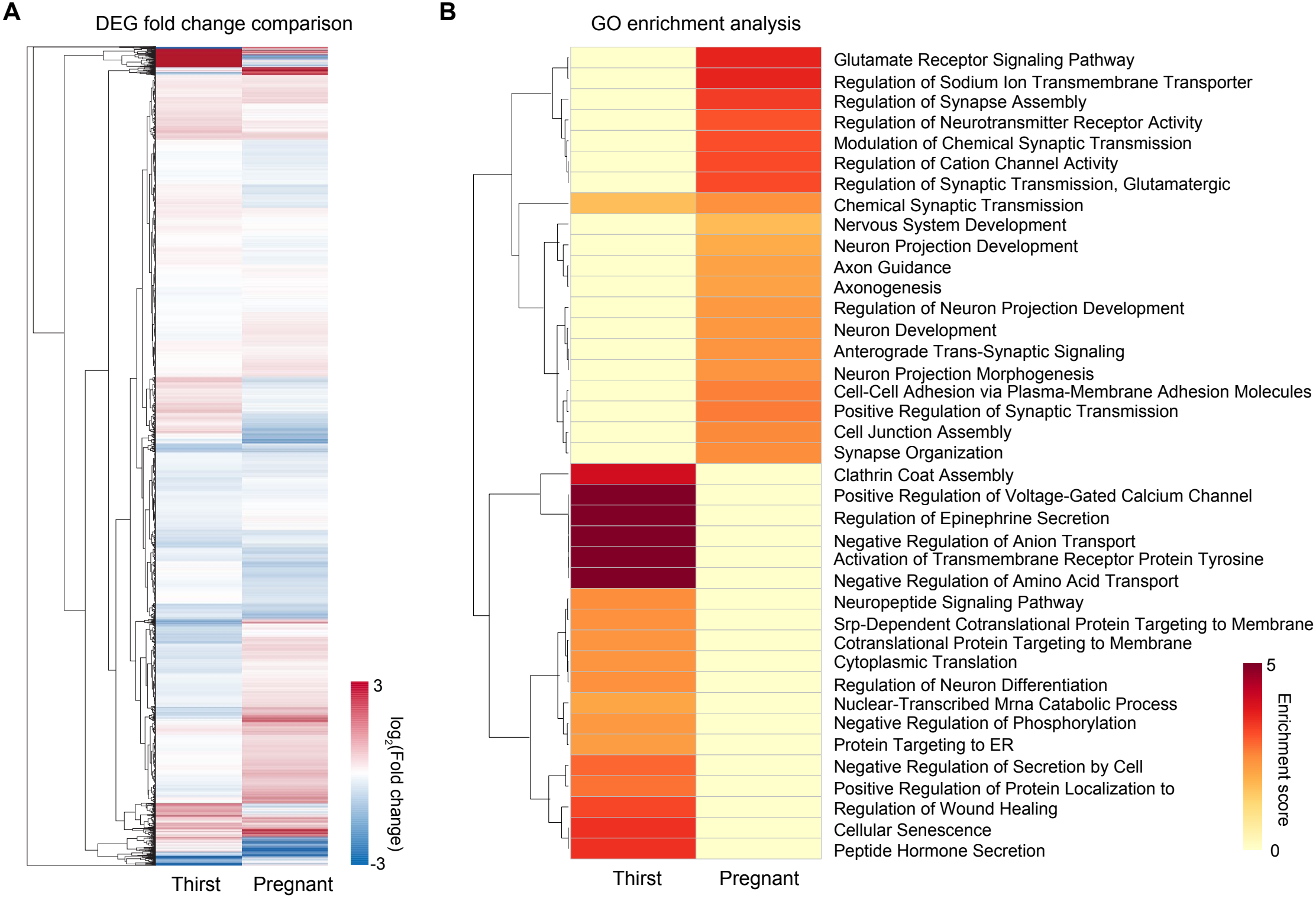
Distinct transcriptomic changes of SFO in thirst versus pregnancy. (**A**) Comparison of DEG log_2_(fold change) values in thirst and pregnancy. Thirst and Pregnancy associated DEGs composed separated clusters. Each row represents DEGs combined from thirst and pregnancy. Pregnant value was averaged from two independent samples. (**B**) GO enrichment analysis of DEGs from thirst and pregnancy. Top 20 biological process terms (with lowest adjusted p-values) are shown. The percentage proportion of DEGs within each GO terms is shown as the enrichment score.

**Figure S3.**
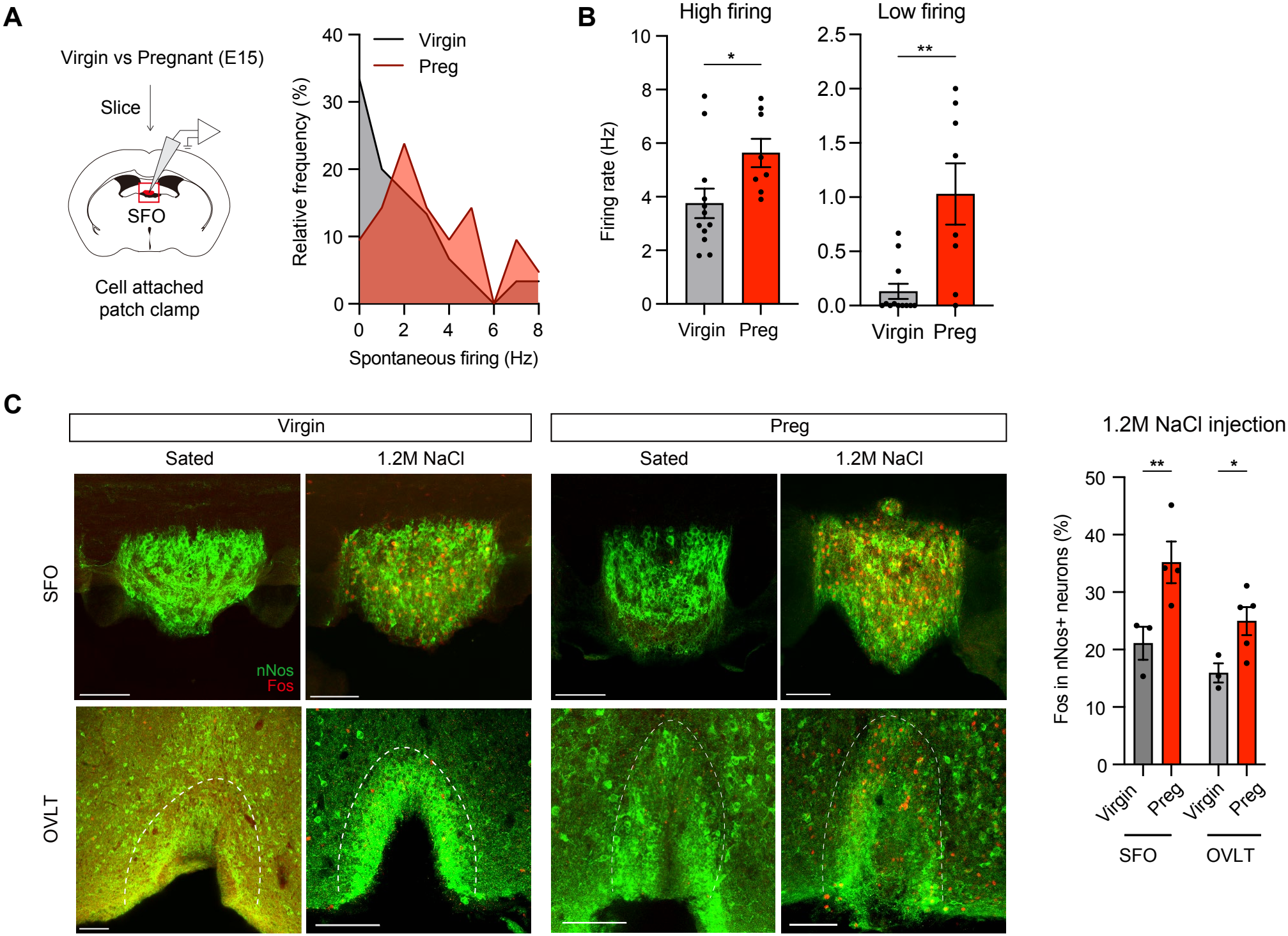
Pregnancy reshapes SFO^CaMKII^ neuronal spontaneous firing and threshold for thirst. (**A**) Distribution of spontaneous firing rate from SFO^CaMKII^ neurons in virgin and pregnant mice. (**B**) Pregnancy elevates spontaneous firing in both highly firing (top 40%, left), and lowly firing (bottom 40%, right) SFO^CaMKII^ neurons. (**C**) Representative immunohistochemistry image for nNos and Fos in sated and 1.2M NaCl injected pregnant (E12-16) and virgin groups (left). Percentages of Fos in nNos+ neurons are shown (right, n = 3-5). Note that there is no Fos expression in sated pregnant SFO and OVLT. Data are shown as mean ± s.e.m. *p<0.05, **p<0.01.

**Figure S4.**
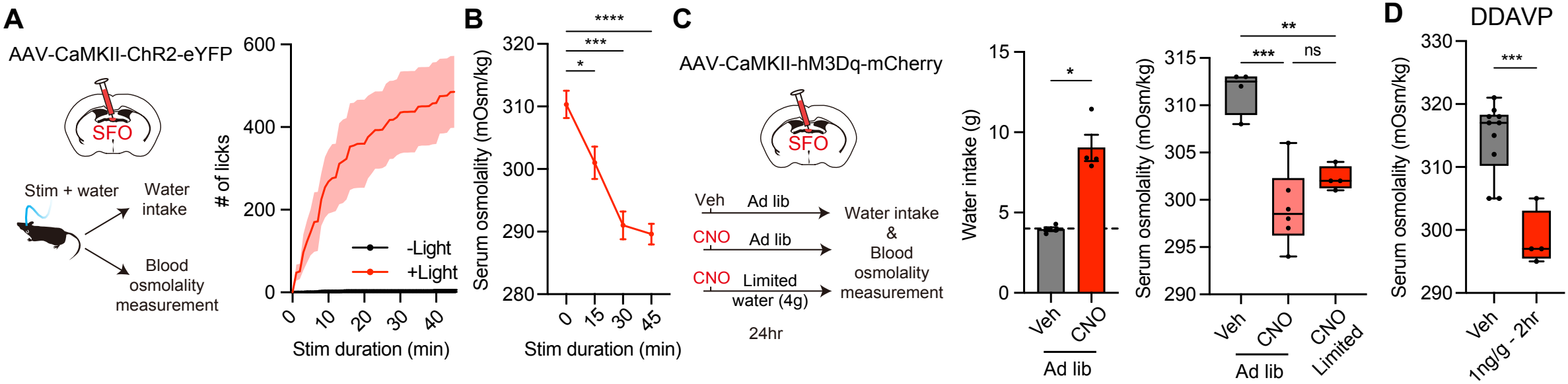
SFO^CaMKII^ activation rapidly reduces serum osmolality. (**A**) Optogenetic activation of SFO^CaMKII^ under ad libitum water access (left). Photostimulation increases water consumption in sated virgin females (right, n = 5 for +Light, n = 3 for -Light). (**B**) Serum osmolality is reduced under optogenetic activation with free water access (n = 5). (**C**) Chemogenetic activation of SFO^CaMKII^ in virgin females (left). Under ad libitum water access, chemogenetic activation of SFO^CaMKII^ neurons increases water consumption (middle) and reduces blood osmolality 24 hours after CNO injection (right, n = 4 for vehicle, n = 6 for CNO-Ad lib group). CNO group also showed robust serum osmolality reduction when their water intake was limited to match the vehicle group (n = 4, CNO-Limited group). (**D**) DDAVP injection slowly reduces serum osmolality. Serum was collected 2 hours after DDAVP injection (n = 10 for vehicle, n= 4 for DDAVP-1ng/g). Vehicle control group data are from Fig. 2C for comparison. Data are shown as mean ± s.e.m. *p<0.05, **p<0.01, ***p<0.001, ****p<0.0001.

**Figure S5.**
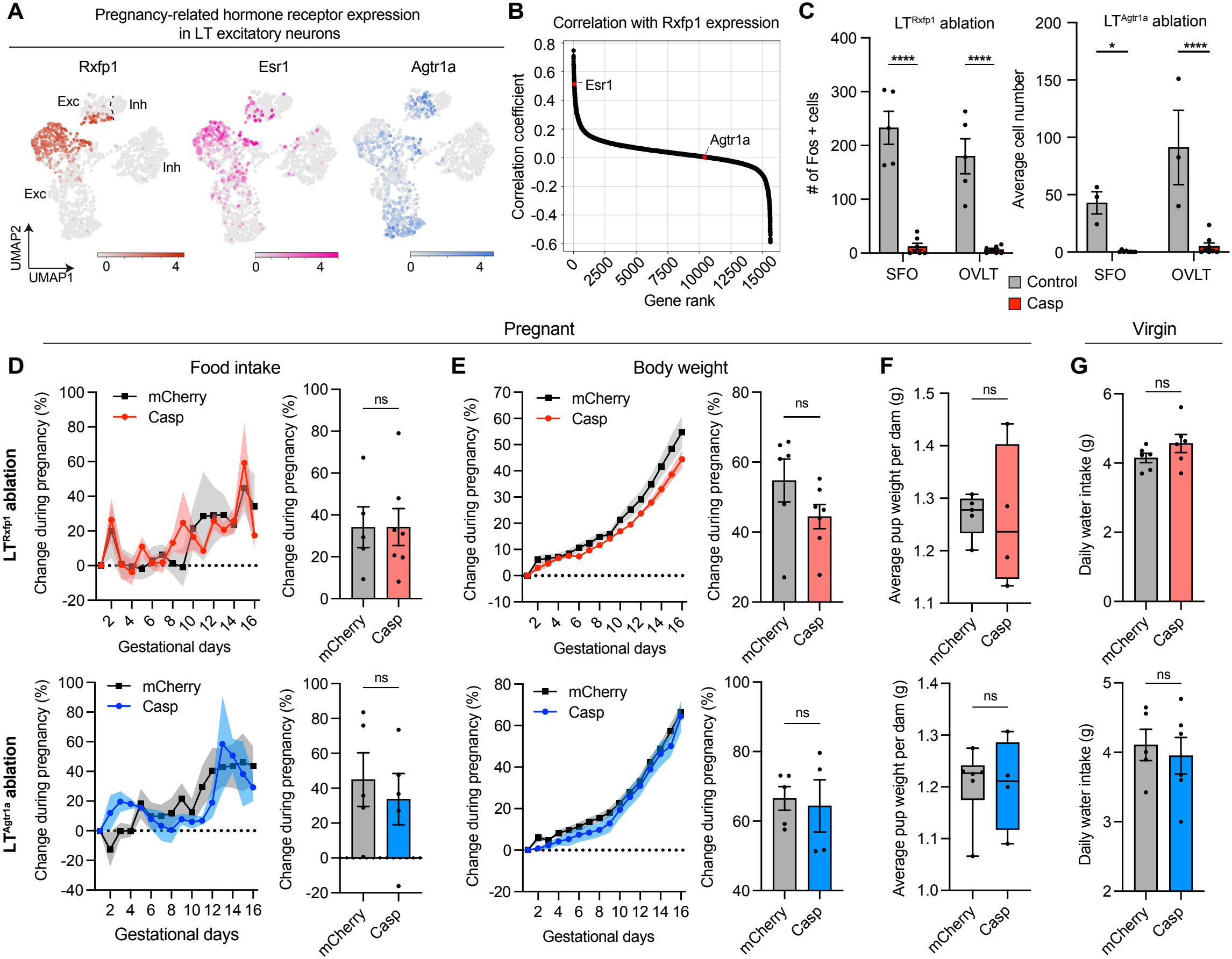
Effect of LT^Rxfp1^ or LT^Agtr1a^ ablation on pregnancy. (**A**) UMAP embedding of Rxfp1, Esr1, and Agtr1a expression in LT neurons from virgin females. (**B**) Correlations between Rxfp1 and Agtr1a expression in LT cells are quantified. (**C**) Validation of LT^Rxfp1^ and LT^Agtr1a^ ablation. Our previous study showed LT^Rxfp1^ neurons largely overlaps with Fos-expressing neurons after 2 M NaCl i.p. injection^17^ (n = 3-8). LT^Rxfp1^ ablated mice did not show Fos expression after 2M NaCl i.p. injection (left). LT^Agtr1a^ ablation was confirmed by in situ hybridization (right). (**D**) Food intake change during pregnancy in LT^Rxfp1^ (top) and LT^Agtr1a^ (bottom) ablated and control groups. Food intake changes in late pregnancy (averaged E15-16) are compared (right, n = 4-7). (**E**) Body weight change during pregnancy in LT^Rxfp1^ (top) and LT^Agtr1a^ (bottom) ablated and control groups. Body weight changes in E16 are compared (right, n = 5-7). (**F**) Average weight of pups in each dam in LT^Rxfp1^ (top) and LT^Agtr1a^ (bottom) ablated and control groups. (n = 4-6). (**G**) Daily water intake of LT^Rxfp1^ (top) and LT^Agtr1a^ (bottom) ablated and control groups (n=6) in virgin states. Data are shown as mean ± s.e.m. *p<0.05, ****p<0.0001.

**Figure S6.**
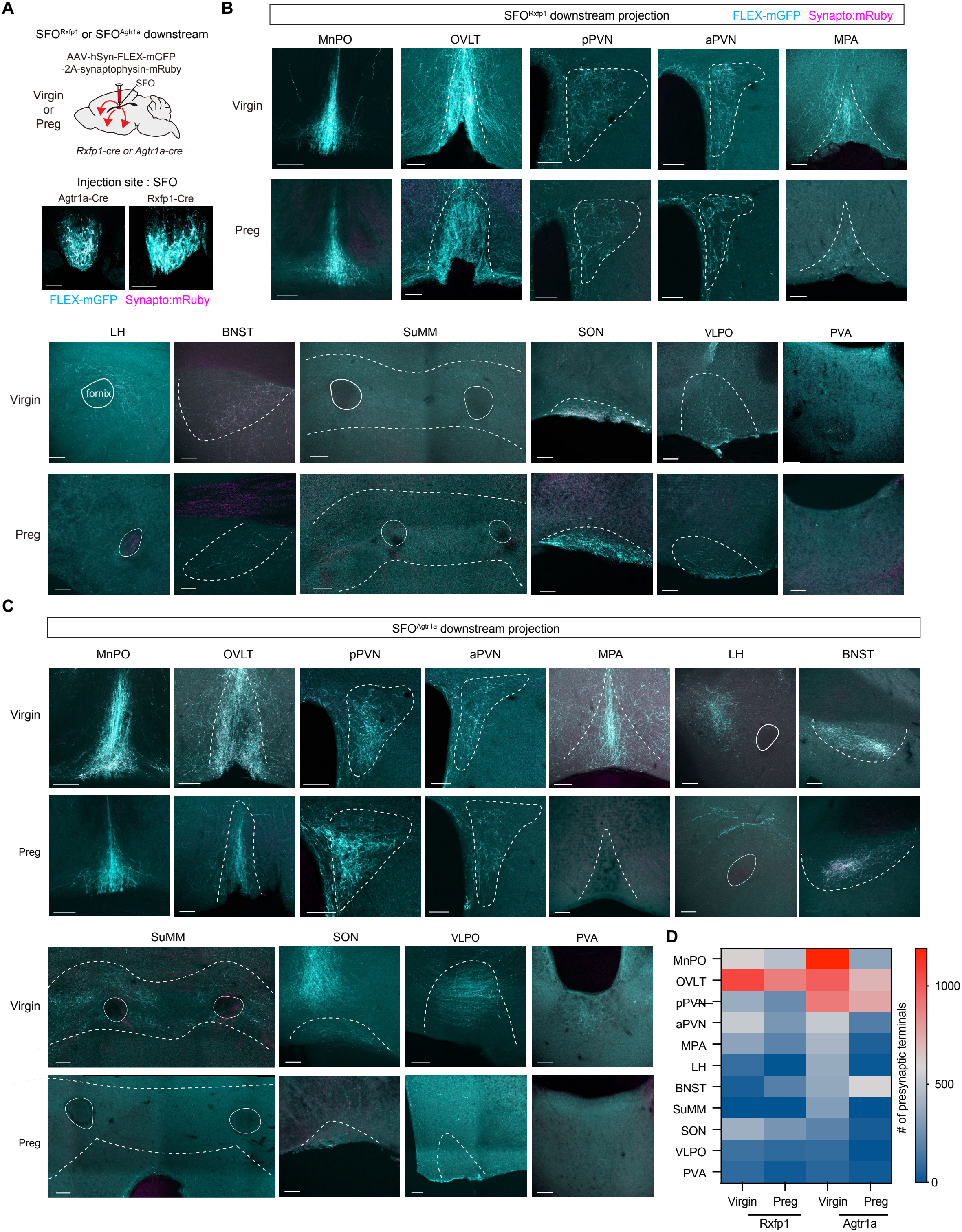
Downstream projection brain regions by SFO^Rxfp1^ and SFO^Agtr1a^ neurons in virgin and pregnant states. (**A**) Downstream projection comparison by labeling presynaptic terminals and axons of SFO^Rxfp1^ and SFO^Agtr1a^ neurons in virgin and pregnant females. Representative images of SFO injection site are shown (bottom, scale bar: 100µm). (**B** and **C**) Representative images of each downstream region with mGFP+ axons and mRuby+ presynaptic terminals from SFO^Rxfp1^ (B) or SFO^Agtr1a^ (C) in virgin and pregnant groups (scale bars: 100 µm). (**D**) Presynaptic terminals counts in each downstream region from SFO^Rxfp1^ and SFO^Agtr1a^ neurons in virgin and pregnant mice are shown (averaged from n = 3-4 for each group).

**Figure S7.**
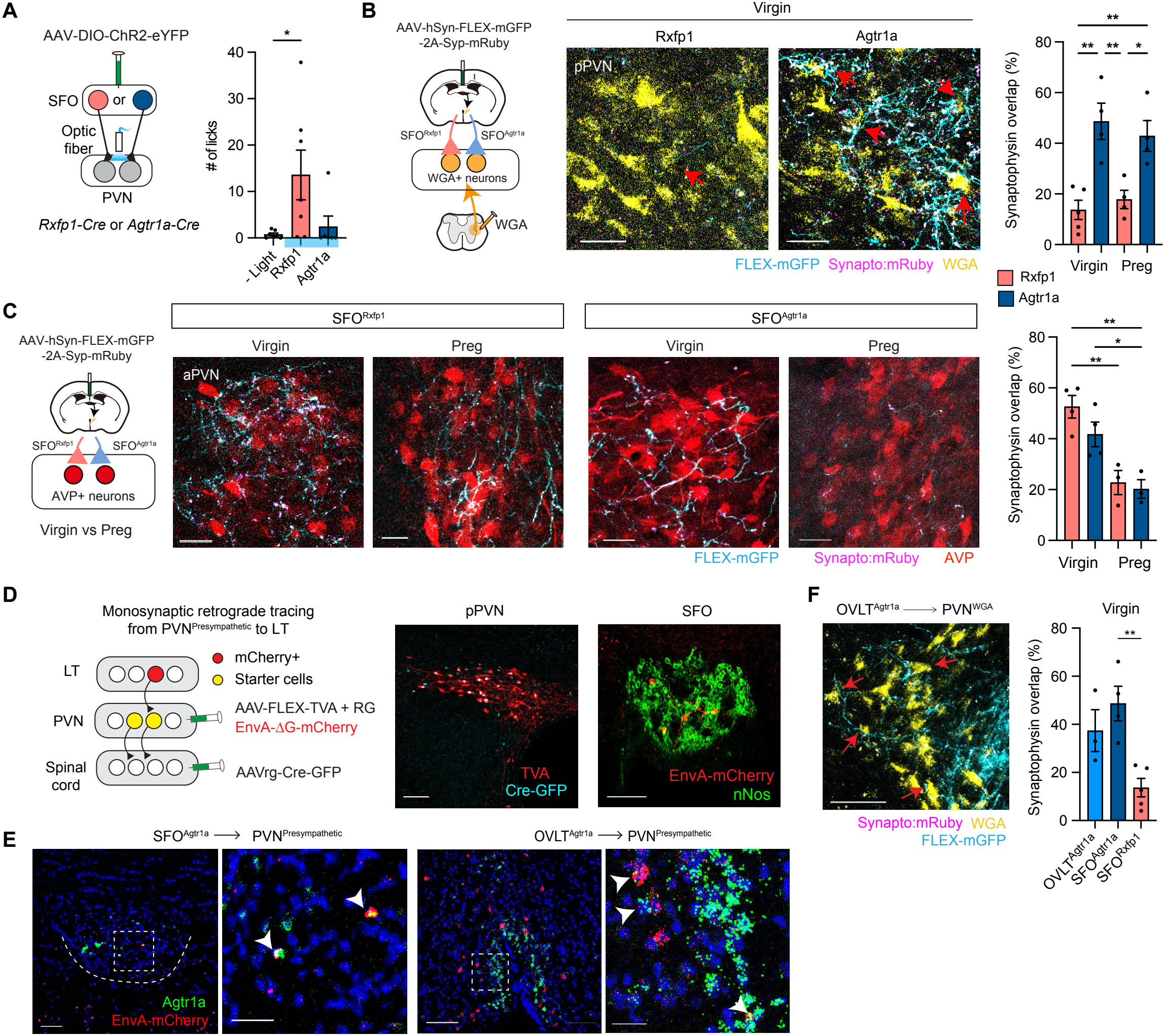
Neural projection of LT^Rxfp1^ and LT^Agtr1a^ neurons to hormonal versus neural brain-kidney circuit. (**A**) Water drinking behavior under axon stimulation of SFO^Rxfp1^ or SFO^Agtr1a^ → PVN. SFO^Rxfp1^ animals without light stimulation was used as -Light control (n = 6-7). (**B**) Presympathetic PVN neurons preferentially connect with SFO^Agtr1a^ than SFO^Rxfp1^ in both virgin and pregnant groups. Representative images in virgin groups (middle, scale bar: 25 µm) and quantification (right) are shown (n = 4). Pregnant group data are reproduced from Fig. 4H for comparison. Red arrows indicate anatomical connectivity. (**C**) PVN^AVP^ neurons preferentially connect with SFO^Rxfp1^ than SFO^Agtr1a^ in virgin groups. PVN^AVP^ connectivity with both populations significantly reduced in pregnant groups. Representative images (middle, scale bar: 25 µm) and quantification are shown (n = 3-4). (**D**) Monosynaptic projection from LT to presympathetic PVN neurons. Starter cells in pPVN were labeled by injecting a retrograde AAV-Cre into the low thoracic IML (middle). EnvA-pseudotyped ΔG rabies virus express mCherry in monosynaptic input. EnvA-mCherry was detected in SFO (right, scale bar: 100 µm). (**E**) LT^Agtr1a^ neurons monosynaptically project to presympathetic PVN neurons. In situ hybridization shows co-localization between EnvA-mCherry and Agtr1a in LT (scale bar: 100µm). Dotted box regions were magnified (scale bar: 25µm). (**F**) OVLT^Agtr1a^ presynaptic terminals overlap with presympathetic PVN neurons. Representative images (left, scale bar: 25 µm) and corresponding quantification (right, n = 3-4) are shown. Red arrows indicate anatomical connectivity. SFO^Agtr1a^ and SFO^Rxfp1^ data are reproduced from Fig. S7B. Data are shown as mean ± s.e.m. *p<0.05, **p<0.01.

**Figure S8.**
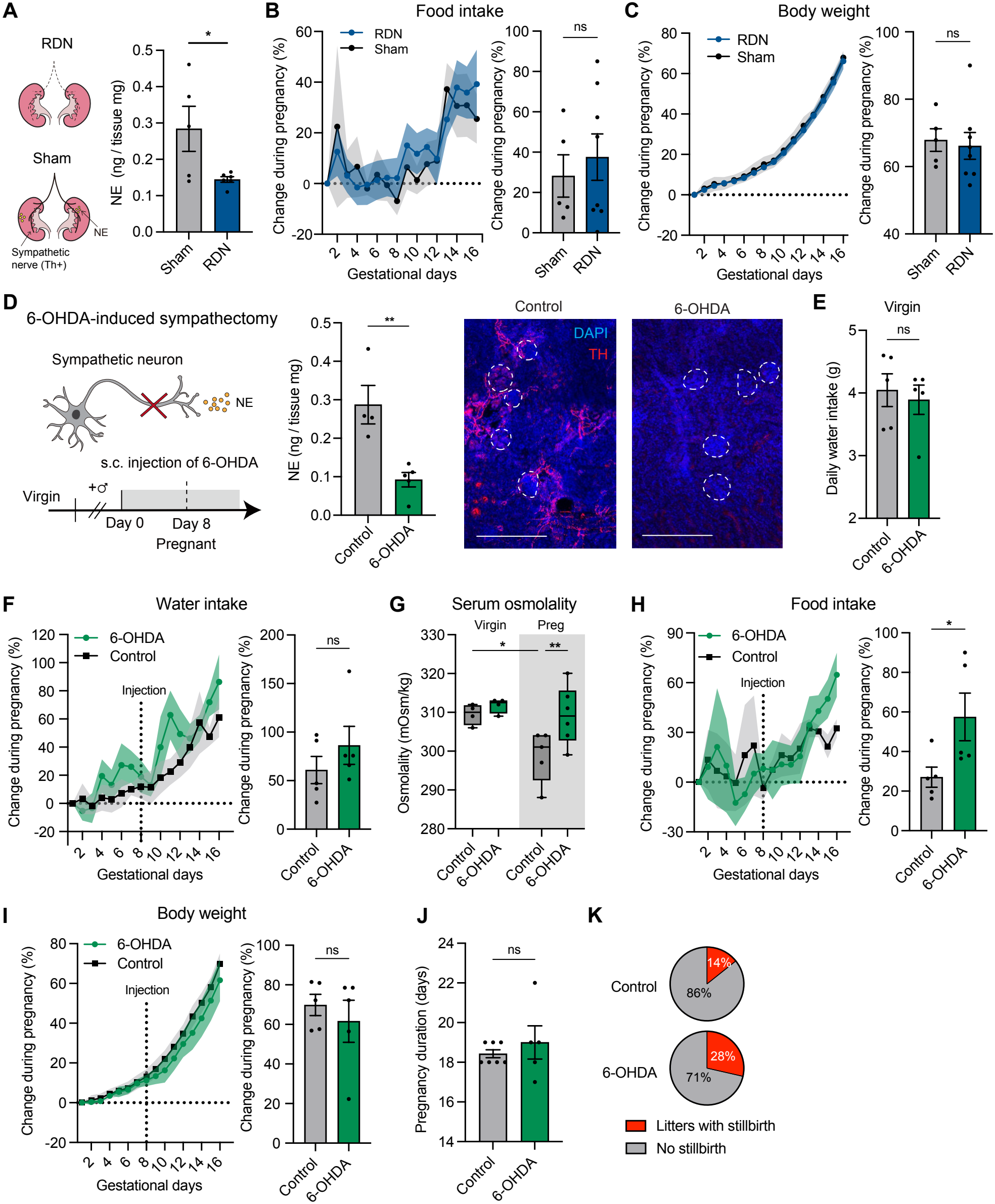
Sympathectomy abolishes the blood osmolality reduction during pregnancy. (**A**) Successful RDN was confirmed by a reduction of renal NE after delivery (left, n = 5-6). (**B** and **C**) Change in food intake (B) and body weight (C) during pregnancy in RDN and Sham groups. Food intake (averaged between E15-16) and body weight change (E16) are shown (right; n = 8 for RDN, n = 5 for Sham). (**D**) Whole-body sympathectomy reduced renal NE (left, n = 5 for 6-OHDA, n = 4 for control). TH+ sympathetic nerves in the kidney were also abolished in 6-OHDA groups (right, scale bar: 250 µm). Glomeruli were labeled in dotted circles. (**E**) Daily water intake in virgin 6-OHDA and control groups are similar (n = 5 for each group). (**F**, **H**, and **I**) Changes in water intake (F), food intake (H), and body weight (I) during pregnancy in 6-OHDA and control groups (left, n = 5). Percentage changes in late gestational stage are shown (right, water intake : E16, food intake : averaged E15-E16, body weight : E16). (**G**) Serum osmolality in virgin and pregnant (E16) 6-OHDA or control groups (n = 4–5). (**J** and **K**) Pregnancy duration (J) and dams with stillbirth (K) in 6-OHDA or control groups. (n = 5 for 6-OHDA; n = 7 for control). Data are presented as mean ± s.e.m. *p < 0.05. **p < 0.01.

**Figure S9.**
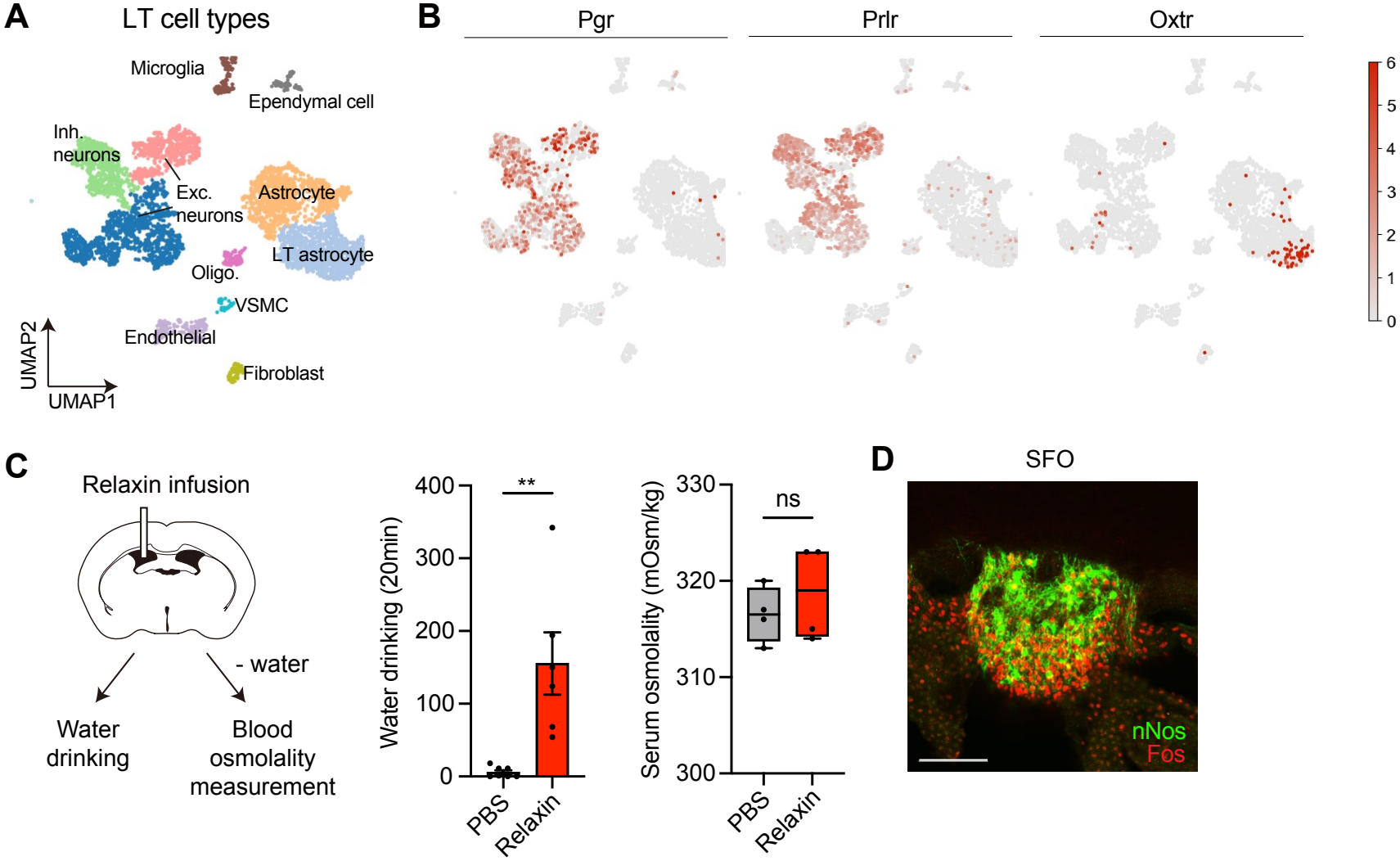
Pregnancy-hormonal receptor expression in LT. (**A**) Cell-type specific clusters in LT from virgin females. Oligo: Oligodendrocyte. VSMC: Vascular smooth muscle cells. (**B**) UMAP embedding of pregnancy-hormone receptors. Pgr: progesterone receptor, Prlr: prolactin receptor, and Oxtr: oxytocin receptor. (**C**) ICV infusion of relaxin (100ng/µl) triggers water drinking behavior (middle), but does not change blood osmolality in 45 minutes (right, n = 4-7). (**D**) ICV infusion of relaxin activates subpopulation of SFO^nNos^ neurons (scale bar: 100µm). Data are presented as mean ± s.e.m. **p < 0.01.

**Table S1.** List of up- or down- regulated DEGs in thirsty virgin females and pregnant females.

| **Gene name** | **Log<sub>2(</sub>Fold change)** | **Padj** |
|---|---|---|
| Bdnf | 3.66595565 | 1.24E-48 |
| 3930402G23Rik | 2.7871798 | 4.53E-80 |
| AY036118 | 2.69612967 | 0 |
| Cartpt | 2.493674 | 2.04E-10 |
| Vgf | 2.44344284 | 1.06E-56 |
| Hes5 | 2.28250305 | 8.60E-38 |
| Pcolce2 | 2.15935242 | 5.45E-57 |
| Wfikkn2 | 2.09292088 | 8.66E-260 |
| Dcpp1 | 1.94172521 | 5.28E-35 |
| Gm19951 | 1.91380831 | 8.60E-80 |
| Ppp1r3c | 1.89941678 | 2.40E-134 |
| Matn2 | 1.86230257 | 1.12E-273 |
| Slco1c1 | 1.84650764 | 6.22E-93 |
| Mafa | 1.83819568 | 2.68E-27 |
| Gm42418 | 1.801538 | 0 |
| Hist1h1e | 1.8008834 | 1.21E-85 |
| Gm9925 | 1.77342928 | 2.70E-23 |
| Etnppl | 1.771985 | 1.22E-139 |
| Cmss1 | 1.75828488 | 0 |
| C2cd4b | 1.74430968 | 3.00E-67 |
| Gm9844 | -3.3065536 | 4.57E-238 |
| Gm32647 | -2.8608582 | 3.77E-41 |
| Gm10260 | -2.6175049 | 8.95E-121 |
| Ccdc85b | -2.608963 | 2.29E-278 |
| Car1 | -2.4706127 | 2.09E-250 |
| Hist1h2ap | -2.4231513 | 6.48E-36 |
| Tbr1 | -2.3834632 | 1.57E-79 |
| Atp5o | -2.3103909 | 5.02E-206 |
| Agbl1 | -2.2659116 | 1.02E-29 |
| Adamts2 | -2.2480769 | 1.11E-89 |
| Gm40271 | -2.2069264 | 0 |
| Gm44151 | -2.1216515 | 9.60E-43 |
| Ccnb1ip1 | -2.081487 | 4.88E-40 |
| Nppc | -2.0548507 | 1.72E-44 |
| Sema3d | -2.0352 | 1.50E-34 |
| Cox7c | -2.0328952 | 0 |
| Trh | -2.0283193 | 8.71E-48 |
| Hmga1 | -2.0127927 | 3.08E-76 |
| Hist2h2aa1 | -2.0110977 | 2.30E-34 |
| Ngb | -2.0003194 | 3.02E-79 |
| Zc3h7a | 2.58976975 | 0.00048103 |
| Rdm1 | 1.86348739 | 1.78E-17 |
| ENSMUSG00000097131 | 1.85147963 | 1.78E-17 |
| Chgb | 1.77901442 | 3.03E-08 |
| Tex14 | 1.61337934 | 6.96E-11 |
| Nme1 | 1.51279581 | 0.00010658 |
| Chga | 1.4499535 | 0.00010658 |
| Tmem176b | 1.3043311 | 0.0001846 |
| Fxyd6 | 1.26933636 | 5.81E-05 |
| Rpl3 | 1.19978188 | 0.00555965 |
| Vat1 | 1.1965994 | 5.81E-05 |
| Ly6h | 1.18051194 | 0.00048845 |
| Prdx3 | 1.1748836 | 0.01260689 |
| Dusp26 | 1.14199425 | 0.00180182 |
| Rpl4 | 1.14173878 | 0.00025939 |
| Ciao1 | 1.13742281 | 0.00980997 |
| Plrg1 | 1.11937262 | 0.00671666 |
| H4c4 | 1.11125342 | 0.00869564 |
| Bex3 | 1.10741875 | 0.01769573 |
| Ubb | 1.09204169 | 5.81E-05 |
| Erdr1 | -1.3454237 | 4.84E-06 |
| Runx1t1 | -1.2660994 | 0.00044389 |
| Pbx3 | -1.241346 | 0.00023507 |
| Neto1 | -1.2314121 | 0.00054982 |
| Adam12 | -1.1854679 | 0.00019917 |
| Foxp2 | -1.1787262 | 0.00014312 |
| Il1rapl2 | -1.1598491 | 0.00026868 |
| Ust | -1.119942 | 0.00089978 |
| Unc13c | -1.1157176 | 0.00079432 |
| ENSMUSG00000098145 | -1.1102145 | 0.00156822 |
| Mgat4c | -1.0799282 | 0.00020405 |
| Zfp385b | -1.0791474 | 0.00046318 |
| Olfm3 | -1.0723257 | 0.00176337 |
| ENSMUSG00000098097 | -1.0698453 | 0.00578488 |
| Grid2 | -1.0552175 | 9.85E-06 |
| Sgcz | -1.0468857 | 5.81E-05 |
| E130307A14Rik | -1.0379625 | 0.00101395 |
| Ptchd4 | -1.0181465 | 0.00322216 |
| Chrm3 | -1.0039169 | 0.00082563 |
| Zcchc12 | 1.00158982 | 0.00048103 |

